# Evolved Deaminase-Assisted Enzymatic Probing Reveals RNA Accessibility Landscapes at Scale

**DOI:** 10.64898/2026.12.21.775640

**Authors:** Hao Yan, Yuan Wu, Wipapat Kladwang, Rhiju Das, Weixin Tang

## Abstract

RNA structure and RNA-binding proteins (RBPs) jointly shape RNA fate, yet current probing methods rely on harsh chemistries, demand high sequencing depth, and do not effectively measure both features in the same experiment. Here we introduce RADAR (<u>R</u>NA <u>A</u>ccessibility profiling via <u>D</u>eaminase-<u>A</u>nnotated <u>R</u>eactivity), an enzymatic probing method that leverages evolved hyperactive deaminases to convert accessible adenosines into inosines, yielding precise, polymerase-compatible mutation signatures. RADAR functions *in vitro* and in live cells, preserves RNA integrity, and generates dense reactivity profiles that resolve conformational heterogeneity and ligand-induced structural changes in riboswitches. Applied to 240 Protein Data Bank-documented RNAs, RADAR achieves superior signal-to-noise ratios and clearly distinguishes paired and unpaired nucleotides using sequencing depths orders of magnitude lower than chemical probing. RADAR further reports RBP occupancy, capturing ribosome footprints on bacterial mRNA *in vitro* and engineered RNA-RBP interactions in cells. Extending the method to cytidine-to-uridine signatures using cytosine deaminases broadens its nucleotide scope. Together, RADAR provides a scalable platform for simultaneous measurement of RNA structure and RBP engagement, allowing direct interrogation of how accessibility governs RNA regulation.

## Introduction

RNA is a critical mediator of cellular regulation^1^. In addition to its role in templating translation, RNA serves myriad functions by folding into intricate structures and mediating molecular interactions at defined times and locations^2, 3^. Accurate determination of RNA structures and interactions is essential for elucidating their biological functions. Biophysical methods such as nuclear magnetic resonance (NMR), x-ray crystallography, and cryogenic electron microscopy (cryo-EM) can determine RNA structure one at a time. However, RNA-only entries account for less than 1% of the Protein Data Bank (PDB)^4^, largely due to their structural flexibility and conformational heterogeneity.

RNase cleavage patterns can be used to infer RNA structure, but they rely on gel-based readouts and thus remain low throughput^5^. Chemical probing assays, such as selective 2’-hydroxyl acylation detected by primer extension (SHAPE)^6^, icSHAPE^7^, dimethyl sulfate sequencing (DMS-seq)^8^, and Structure-seq^9^, offer high-throughput alternatives. In these assays, nucleotide reactivity is probed using small molecules: DMS methylates the Watson-Crick faces of exposed adenosine (*N*^1^) and cytidine (*N*^3^)^8, 9^; while SHAPE reagents acylate the 2’-hydroxyl of the backbone^6^. As adducts strongly impede reverse transcription (RT), chemical probing yields primarily truncated complementary DNA (cDNA) with few informative nucleotides, even in mutational profiling (MaP) where the intended reactivity signals are mutations rather than RT stops^10^. The low information density and high noise necessitate signal averaging from hundreds to thousands of reads, and even deeper sequencing is needed to resolve structural heterogeneity^11, 12^.

In addition to intrinsic folding propensities, accessibility of cellular RNA is dynamically regulated by RNA-binding proteins (RBPs). RNA-RBP interactions can be measured for individual RBPs using UV crosslinking and immunoprecipitation methods like CLIP^13^ and enhanced CLIP^14^. Although powerful, these protein-centric approaches fail to delineate how multiple RBPs act cooperatively or competitively to dictate the fate of an RNA molecule. Chemical probing has been adapted to map RBP footprints, but small molecules, especially DMS, are relatively insensitive to protein occupancy^7, 8^. Besides, as chemical probing yields primarily short reads, long-range crosstalk across RBPs, or between RBPs and structural motifs, is often lost^15^. Although covariation-based methods or deep learning models can classify reads into different folding and RBP-binding states, such strategies rely on reads covering all regions of interest and hence favor long reads and high sequencing depth^16, 17^. Collectively, methods that are sequencing efficient, sensitive to both RNA structure and RBP engagement, and capable of preserving long-range crosstalk remain lacking.

Here, we introduce <u>R</u>NA <u>A</u>ccessibility profiling via <u>D</u>eaminase-<u>A</u>nnotated <u>R</u>eactivity (RADAR), an enzymatic probing method that leverages evolved hyperactive deaminases to label exposed nucleotides *in vitro* or in cells. RADAR generates RT-compatible marks – inosine and uridine – from adenosine and cytidine, respectively, and is sensitive to both RNA structure and RBP engagement. Compared to state-of-the-art chemical probing methods, RADAR achieves superior signal-to-noise ratios while reducing sequencing demand by orders of magnitude, making large-scale accessibility profiling practical.

## Results

### Mapping RNA accessibility *in vitro* and *in cellulo* using evolved hyperactive deaminases

We hypothesized that solvent exposed nucleotides in RNA, in addition to being readily modified by small molecules during chemical probing, are also susceptible to enzymatic deamination (**Fig. 1a**). To test this hypothesis, we employed TadA8r, a variant of the *E. coli* tRNA adenosine deaminase (TadA) evolved to catalyze robust adenosine-to-inosine conversion (A-to-I; read as A-to-G in sequencing) both *in vitro* and in cells^18–21^. As a naturally occurring RNA modification, inosine base-pairs with cytidine and supports facile cDNA synthesis. We previously showed that TadA8r enabled quantitative, base-resolution detection of *N*^6^-methyladenosine (m^6^A), a method we named eTAM-seq^22, 23^. As m^6^A constitutes only 0.2-0.6% of As in human mRNA^24^, eTAM-seq requires near-complete deamination of unmodified As for accurate detection, underscoring the catalytic potency of TadA8r. During the development of eTAM-seq, we noticed that inaccessible regions, such as those in rRNA, tend to resist deamination. While conversion resistance was circumvented by fragmenting mRNA into shorter pieces in eTAM-seq, here we exploit this feature to profile RNA accessibility in full-length, unfragmented molecules.

**Figure 1:**
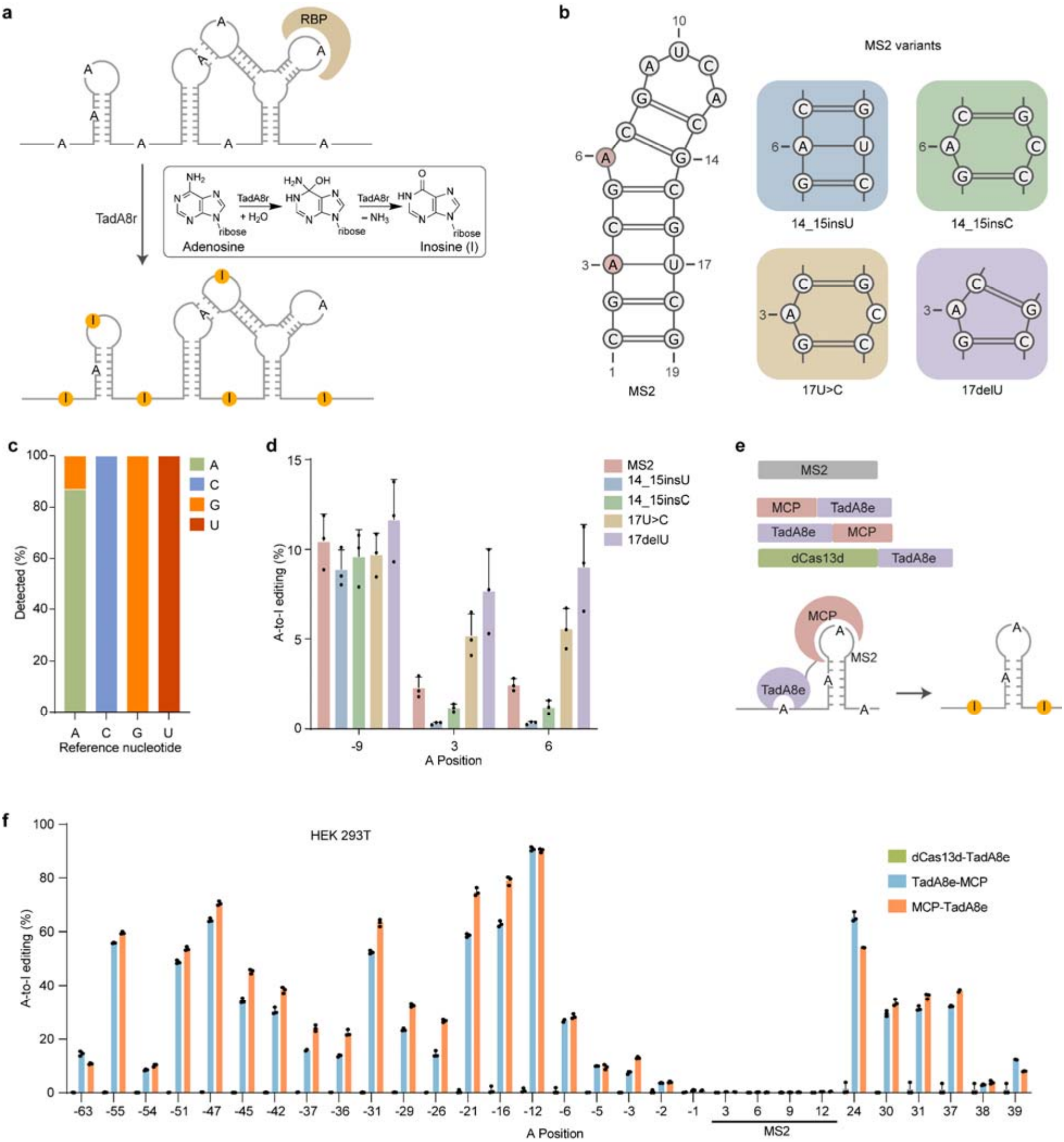
Profiling RNA accessibility using evolved hyperactive deaminases. **a.** Schematic of <u>R</u>NA accessibility profiling via <u>D</u>eaminase-<u>A</u>nnotated <u>R</u>eactivity (RADAR). RADAR detects accessible As in RNA as A-to-G mutations and is sensitive to both RNA structure and RBP binding. **b.** Secondary structures of the MS2 RNA and its variants. **c**. Types of nucleotide modifications generated by RADAR in the MS2 RNA. Mutations were detected and quantified by next-generation sequencing. **d.** RADAR-reported reactivity at A–9, A3, and A6 of the wildtype MS2 RNA and four variants. **e.** Design of RADAR for *in cellulo* profiling of MS2-MCP interactions. **f.** RADAR-reported reactivity along the MS2 RNA in HEK293T cells. dRfxCas13d-TadA8e was included as a recruitment-free control. Data are presented as mean ± s.d. with three biological replicates.

To test whether enzymatic deamination is sensitive to RNA secondary structures, we incubated TadA8r with a stem-loop RNA derived from the bacteriophage MS2 (**Fig. 1b**)^25^. While minimal mutations were detected at C (0.1 ± 0.1%), U (<0.1%), and G (0.1 ± 0.1%), 13.1 ± 10.1% of A was converted into G, confirming that TadA8r generates reactivity signals as A-to-G mutations (**Fig. 1c**). Further inspection revealed that As outside the stem, e.g., A–9 in the linear region and A9/A12 in the loop, were deaminated to 10.5%, 10.6%, and 21.3%, respectively (up to 45.1% for non-stem As), whereas A3 and A6 showed much lower reactivity (2.3% and 2.4%, respectively; **Fig. 1d**), indicating limited accessibility within the stem. A3, which is perfectly paired with U17 in the wildtype sequence, was more readily deaminated when U17 was mutated to C or deleted to disrupt the base pair (5.2% and 7.7%; **Fig. 1d**). Similarly, A6, originally a single nucleotide bulge, became less reactive when a U or C was inserted between G14 and C15 to form an A-U pair or an A-C wobble pair (0.3% and 1.2%; **Fig. 1d**). The reactivity of A–9 outside the stem remained unchanged in all mutants.

Our chosen RNA stem-loop binds the MS2 coat protein (MCP) with high affinity and specificity, a feature widely exploited in synthetic biology and RNA imaging^26, 27^. Here we use this model system to test whether enzymatic deamination can sense RBP binding in HEK293T cells (**Fig. 1e**). When tethered to the N- or C-terminus of MCP, TadA8e, another hyperactive TadA variant, efficiently processed As outside the stem-loop (A–63 to A–2 and A24 to A39, mean reactivity: 34.9%; **Fig. 1f**). The MS2 stem-loop, in contrast, was protected by MCP and conferred minimal editing (A–1 to A12: mean reactivity: 0.4%; **Fig. 1f**). A control construct lacking recruitment, dRfxCas13d-TadA8e, yielded little editing. Together, these results confirm that hyperactive deaminases are sensitive to both secondary structure and RBP engagement, laying the foundation for enzymatic RNA accessibility profiling *in vitro* and in cells (hereafter referred to as RADAR).

### RADAR is sensitive to RNA tertiary structure

In addition to Watson-Crick base pairing and wobble interactions, RNA can fold into sophisticated tertiary structures. We next asked whether RADAR could sense accessibility changes upon tertiary structure formation and chose the thiamine pyrophosphate (TPP)^28^ and guanine riboswitches^29^, both of which fold into well-defined tertiary structures in the presence of the ligand (**Fig. 2a** and **Supplementary Fig. 1**). These riboswitches have also been studied by chemical probing^10, 30, 31^, making them ideal targets to benchmark RADAR.

**Figure 2:**
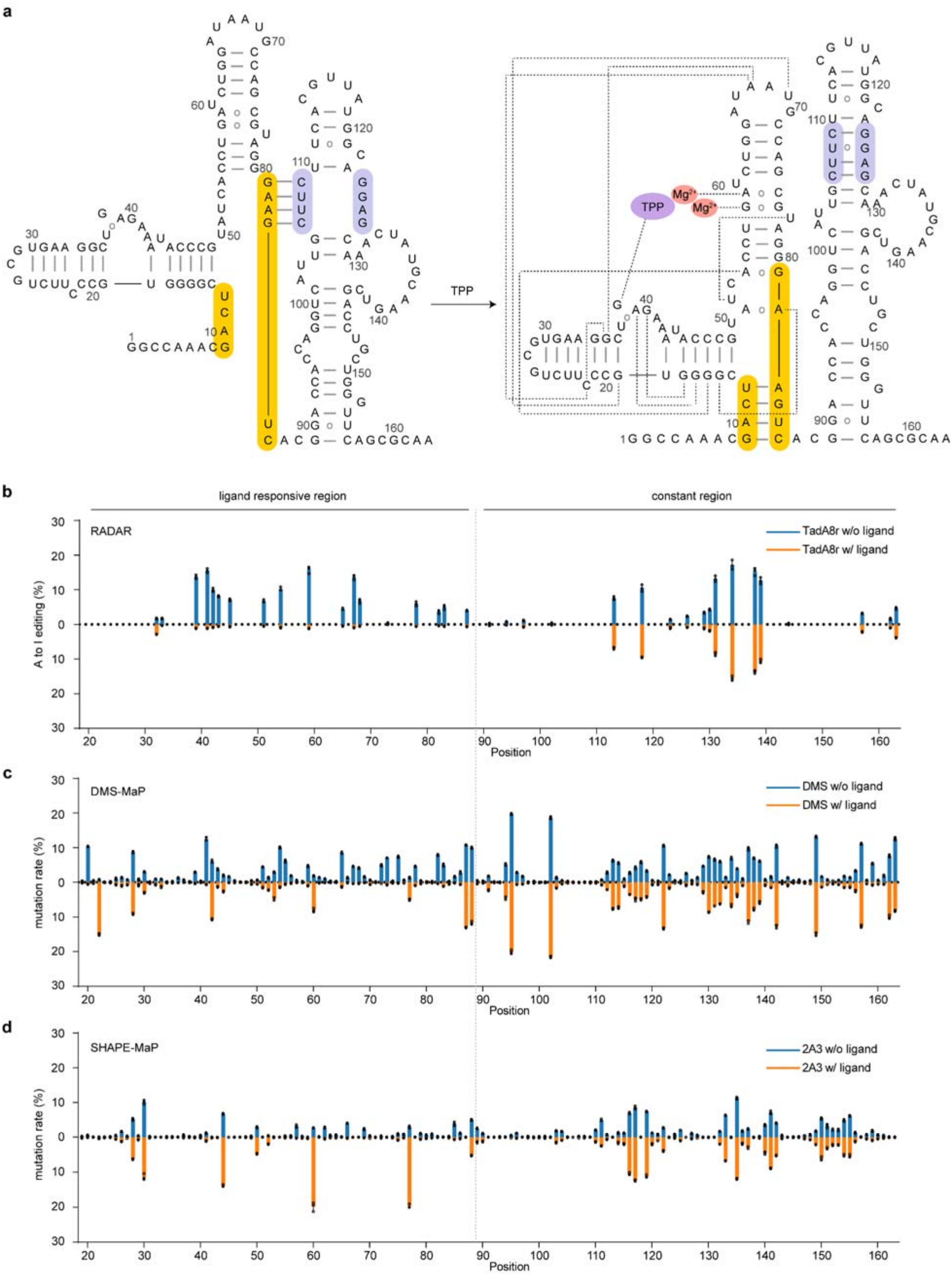
RADAR captures RNA tertiary structure. **a.** Structural rearrangement of the TPP riboswitch upon ligand binding. Reproduced from ref. ^33^. **b-d.** Mutation rates across the TPP riboswitch RNA reported by RADAR (**b**), DMS-MaP (**c**), and SHAPE-MaP (**d**) in the presence and absence of TPP. Data are presented as mean ± s.d. with three biological replicates.

We incubated the TPP riboswitch with 20 µM TadA8r, 320 mM DMS, or 100 mM 2A3 (a SHAPE reagent) in the presence or absence of 10 µM TPP, and subjected the resulting RNA to RT-PCR followed by deep sequencing. Nucleotide reactivity was plotted as A-to-G mutations for RADAR and as mutations at all four bases for DMS-MaP and SHAPE-MaP. Note that the slightly basic condition used in our assay allowed DMS to generate mutations at nucleotides beyond the expected A and C, though these occurred at much lower levels^32^. The U100-A163 segment remains unchanged upon TPP binding^33^; accordingly, its reactivity with TadA8r, DMS, or 2A3 showed no significant difference with or without the ligand (**Fig. 2b-d**). In contrast, the ligand-responsive region (G9-A87) experienced a sharp drop in reactivity with TPP, most pronounced with RADAR (mean reactivity: 7.5% to 0.8%). DMS-MaP and SHAPE-MaP also reported reduced reactivity (2.7% to 1.6% and 1.0% to 0.3%), albeit to a lesser extent. Interestingly, U44, U60, and U77 displayed increased reactivity in the presence of TPP in SHAPE-MaP, consistent with observations by Siegfried *et al*^10^, while RADAR did not capture these changes because U falls outside its substrate scope. Importantly, cDNA synthesis was far more efficient with RADAR than with DMS-MaP or SHAPE-MaP, both of which rely on lesion-tolerant, high-processivity group II intron-encoded RTs^34, 35^.

Similar observations were obtained with the guanine riboswitch: mean reactivity of the ligand-responsive region (C14-G82)^36^ dropped from 22.0% to 6.8% with RADAR and from 1.3% to 0.5% with DMS-MaP, while mean reactivity of the constant region (A83-A171) remained largely unchanged (20.9% to 16.8% with RADAR and 1.5% to 1.6% with DMS-MaP; **Supplementary Fig. 1**). Despite minor reactivity variations at some nucleotides, SHAPE-MaP appeared less sensitive to this guanine-induced structural rearrangement: mean reactivity in both ligand-responsive and constant regions remained largely unchanged (0.5% to 0.6% for C14-G82 and 0.5% to 0.8% for A83-A171). We note that RADAR yielded mean reactivities of 6.5% and 21.0% in the two chosen riboswitches (up to 73.9%; ligand-bound states), and even at these mutation rates, we observed minimal non-specific labeling (e.g., spurious signals in the ligand-responsive region), indicating that dense RADAR signals do not compromise RNA structural integrity. Taken together, RADAR generates dense reactivity signals, is sensitive to tertiary structure, and may be less responsive to subtle accessibility changes due to its A-only substrate scope.

### Deconvolution of coexisting RNA conformations by RADAR

RNA structural heterogeneity is critical to its function, but deconvoluting coexisting conformations remains challenging. To test if RADAR can deconvolute alternative RNA conformations, we employed DRACO (Deconvolution of RNA Alternative Conformations)^12^, a computational method that combines spectral deconvolution and fuzzy clustering of mutational profiling data. Applied to the TPP riboswitch, DRACO analysis of RADAR data (20,000 reads) identified two distinct conformations in the absence of the ligand and a single, unique conformation in its presence (**Supplementary Fig. 2a-b**).

We next pooled sequencing reads from the two experimental conditions (70% holo, 30% apo) to simulate a heterogeneous sample, and DRACO successfully resolved all three expected conformational states (**Supplementary Fig. 2c**). We further challenged the method by titrating sequencing depth. Remarkably, DRACO accurately predicted all three conformations with as few as 5,000 reads (**Supplementary Fig. 2d**). In contrast, while ligand-free and ligand-present DMS-MaP data (30,000 reads) revealed three and one conformational states, respectively, DRACO recovered only three of the four expected states from the mixed population (**Supplementary Fig. 3**). DRACO appeared unsuitable for SHAPE-MaP data (27,000 reads) and predicted a single conformation regardless of the ligand status (**Supplementary Fig. 4**). While DRACO is designed for DMS-MaP and not tailored for RADAR, these findings demonstrate that RADAR generates sufficiently rich reactivity signals for reliable deconvolution of co-existing conformations, even at shallow sequencing depth.

### High-throughput structural probing by RADAR

We next tested whether RADAR is compatible with high-throughput structural probing and chose the 240 RNA sequences with 3D structures documented in the PDB^37^. These RNAs were prepared in a pooled fashion and subjected to RADAR followed by RT-PCR and deep sequencing (**Fig. 3a** and **Supplementary Fig. 5**). Polyacrylamide gel electrophoresis (PAGE) analysis revealed that only trace amounts of cDNA were obtained from DMS- and 2A3-treated samples, but TadA8r treatment yielded robust cDNA synthesis (**Supplementary Fig. 6**). Reactivity reported by two biological replicates showed high correlation (Pearson’s r = 0.98; **Fig. 3b**), suggesting that RADAR profiles RNA folding in a consistent manner.

**Figure 3:**
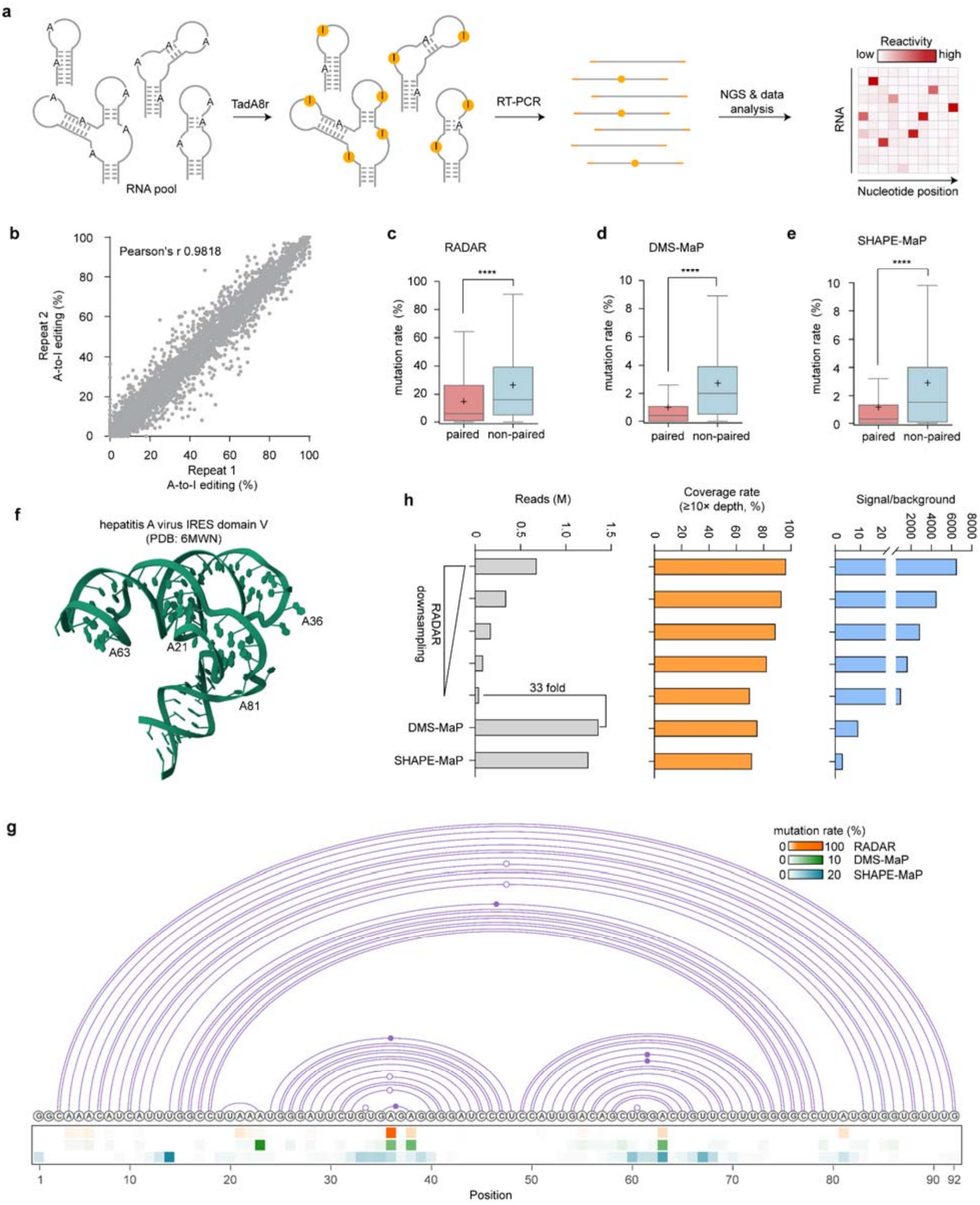
RADAR enables high-throughput structural profiling of 240 PDB RNAs. **a.** Schematic of pooled structural profiling by RADAR. **b.** Correlation analysis of nucleotide reactivity reported by two RADAR replicates. **c-e.** Mutation rates of paired and unpaired nucleotides measured by RADAR (**c**), DMS-MaP (**d**), and SHAPE-MaP (**e**). Nucleotide pairing status was determined using PDB structures. Box plots denote the median (center line) and first and third quartiles (box bounds), with whiskers extending to ±1.5× interquartile range. The plus sign (+) indicates the mean value. Statistical analysis was conducted using a two-tailed Student’s t-test (****: P < 0.0001). **f.** Crystal structure of hepatitis A virus IRES domain V (PDB: 6MWN). As in accessible loops are annotated. **g.** Mutation rates across hepatitis A virus IRES domain V reported by RADAR, DMS-MaP, and SHAPE-MaP. RNA secondary structures are annotated using an arc diagram (produced by VARNA^70^). Arcs alone, arcs with a holo dot, and arcs with a solid dot indicate Waston-Crick base pairs, wobble base pairs, and non-canonical base interactions, respectively. Heatmaps represent data averaged from two biological replicates for RADAR and from single experiments for DMS-MaP and SHAPE-MaP. **h.** Comparison of sequencing read requirement, coverage, and signal-to-background ratios across different profiling methods. Reactive nucleotides sequenced to ≥10 reads are considered covered, regardless whether these reads are sufficient to define nucleotide reactivity. Signal-to-background is defined as the ratio of the A mutation rate in the treated sample to the A mutation rate in untreated control.

We grouped nucleotides as paired and unpaired based on PDB structures. Unpaired nucleotides showed significantly higher reactivity (median: 16.2%) than paired ones (5.9%) with RADAR (**Fig. 3c**). As the same RNA library was previously probed by DMS-MaP and SHAPE-MaP for the Ribonanza initiative^38, 39^, we reanalyzed their background-subtracted reactivities and found that both methods also readily distinguished paired from unpaired residues (median: 0.4% vs 2.0% for DMS-MaP; 0.3% vs 1.5% for SHAPE-MaP; **Fig. 3d-e**). Reactivities derived from the three methods, however, showed limited correlation (Pearson’s r = 0.09-0.22), even between DMS-MaP and SHAPE-MaP (Pearson’s r = 0.17; **Supplementary Fig. 7**). This likely reflects nonlinear relationships between accessibility and reactivity across different reagent chemistries.

We manually inspected a few representative RNAs, including hepatitis A virus internal ribosome entry site (IRES) domain V^40^ and the hepatitis C IRES pseudoknot domain^41^ (**Fig. 3f-g** and **Supplementary Fig. 8**). Most RADAR signals emerged in flexible loops, which also conferred high DMS reactivity. SHAPE-MaP, owing to its ability to react with all four nucleotides, yielded denser reactivity maps, and signals in all cases clustered in loop or other unstructured regions. Collectively, all three approaches separate paired and unpaired residues and reliably label accessible regions in RNA.

During high-throughput profiling, sequencing depth becomes a major bottleneck. Due to low signal density and frequent RT drops, DMS-MaP and SHAPE-MaP typically require >1,000 uniquely mapped reads to achieve adequate signal-to-noise ratios. The associated sequencing cost can be prohibitive for tasks involving millions of RNAs, such as training deep-learning models to predict RNA structures^39^. In contrast, RADAR generates dense reactivity signals without fragmenting RNA or blocking cDNA synthesis (**Supplementary Fig. 6**), which greatly lowers sequencing demand. Indeed, with only ∼3% sequencing reads, RADAR captured reactive nucleotides to a degree comparable to DMS-MaP and SHAPE-MaP (71.3-75.4% with ≥10 reads; **Fig. 3h**). Moreover, with this substantially downsampled dataset, RADAR achieved a signal-to-noise ratio significantly higher than the two chemical probing methods (mean: 977.0 vs. 9.0 and 3.0; **Fig. 3h**). These results suggest that RADAR lowers sequencing demand for RNA structural profiling by orders of magnitude, making large-scale studies feasible.

### RADAR captures ribosome-mRNA interactions

In addition to intrinsic folding properties, RADAR also responds to RBPs that shield RNA from TadA8r-catalyzed deamination. To showcase this sensitivity, we used ribosome-mRNA interactions as a model. During translation, ribosomes traverse the mRNA, generating sporadic, transient footprints that average out at the population level. To create stable footprints, we applied retapamulin, an antibiotic that binds to the peptidyl transferase center of bacterial ribosomes and blocks translation initiation^42, 43^, thereby arresting ribosomes at translation start sites (**Fig. 4a**). Using a model dihydrofolate reductase (*dhfr*) mRNA and an *in vitro* translation system, we compared RADAR reactivity profiles with and without retapamulin. In the absence of retapamulin, A–17 to A13 surrounding the translation start site showed mean reactivity of 26% (6%-49%; **Fig. 4b**). The addition of retapamulin rendered this region almost fully protected (mean reactivity: 5%), whereas reactivity of distal A sites, such as A24 and A30, remained unaffected (26-56%).

**Figure 4:**
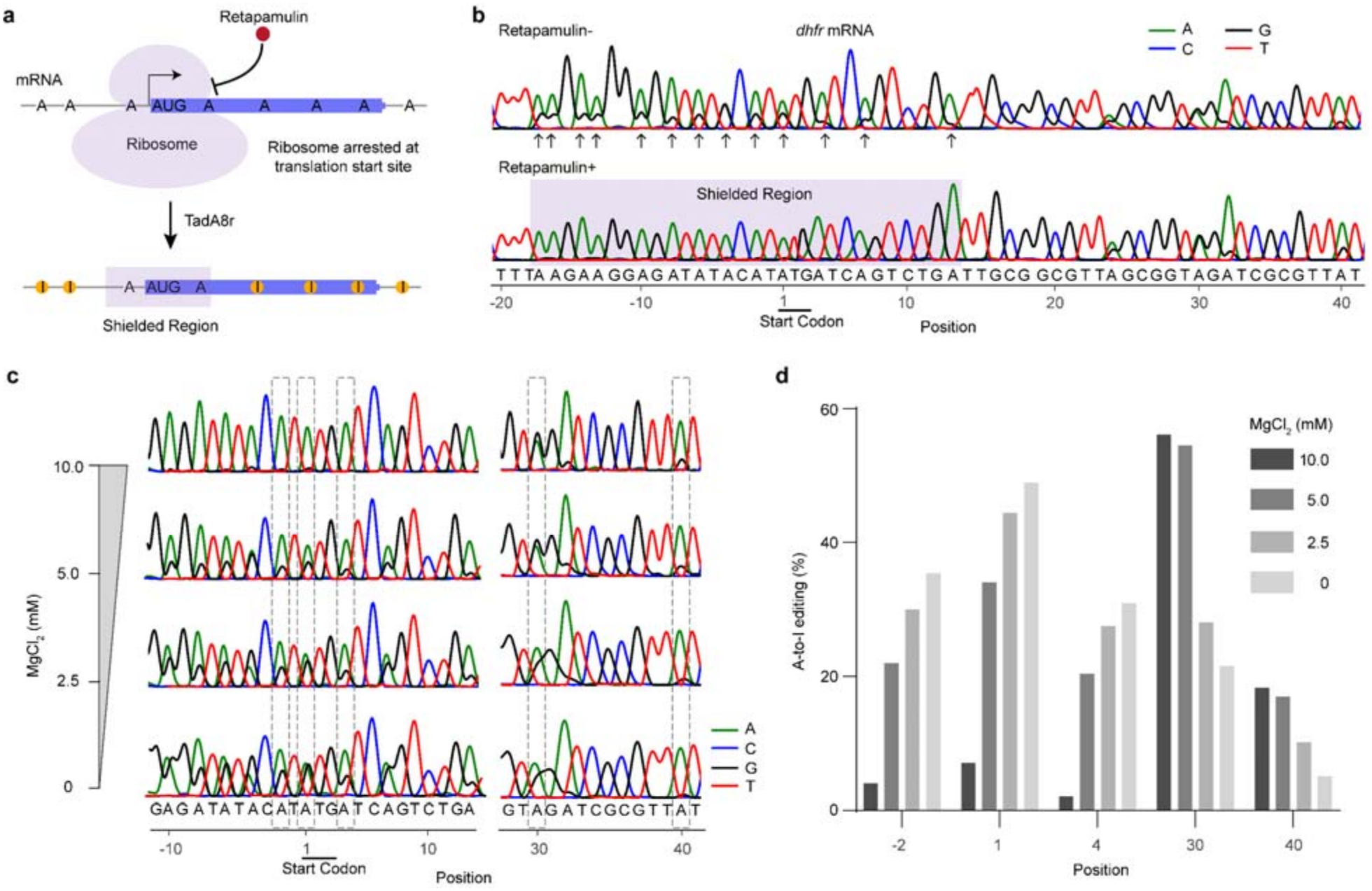
RADAR detects ribosome-mRNA interactions. **a.** Profiling ribosome footprints using RADAR in the presence of retapamulin. Ribosome binding protects mRNA from TadA8r-catalyzed A-to-I conversion, creating a footprint of reduced reactivity. Retapamulin stalls ribosomes at the start codon. **b.** Sanger sequencing traces of cDNA from TadA8r-treated *dhfr* mRNA in the absence (−) and presence (+) of retapamulin. The region exhibiting reduced A-to-I conversion upon retapamulin treatment is highlighted by light purple shading. **c.** Effects of MgCl_2_ on RADAR-captured ribosome footprints in the presence of retapamulin. Representative A sites in protected and exposed regions are boxed. **d.** Reactivities of representative A sites surrounding the *dhfr* start codon. A–2, A1, and A4 are shielded by ribosomes arrested at the start codon, whereas A30 and A40 are exposed. Panels **c** and **d** are derived from the same RADAR experiment.

Because ribosome integrity depends on magnesium^44, 45^, we titrated the Mg^2+^ concentration from 10 mM to 0. While the translation start site was protected at 10 mM Mg^2+^ (reactivity: 7%), this protection was weakened at 5 mM Mg^2+^ and was completely diminished at lower Mg^2+^ concentrations (reactivity: 34%, 44%, and 49% with 5, 2.5 and 0 mM Mg^2+^, respectively; **Fig. 4c-d**). In contrast, distal A sites showed slightly higher reactivity at elevated Mg^2+^ concentrations, confirming that the observed loss of protection arises from ribosome dissociation rather than altered TadA8r activity. These results align with the recommended Mg^2+^ concentration for ribosome profiling in both bacteria^46^ and eukaryotic cells^47, 48^ (5-15 mM). Additionally, ribosome footprints were stable between 37 °C and 53 °C (**Supplementary Fig. 9**), well beyond physiological levels. Temperatures higher than 53 °C were not tested due to compromised TadA8r activity^23^.

### Translation start site profiling in the *E. coli* transcriptome

With ribosome footprints successfully captured in a model mRNA, we next applied RADAR to the *E. coli* transcriptome. We subjected rRNA-depleted *E. coli* total RNA to an *in vitro* translation system and conducted RADAR in the presence or absence of retapamulin. When inspecting individual genes such as *rpsO* that encodes the ribosomal protein S15, ribosome footprints at the translation start site were clearly observed (**Fig. 5a-b**). Unlike the near-complete protection observed for the *dhfr* mRNA, the *rpsO* translation start site retained partial reactivity in the presence of retapamulin (∼80% protection at the start codon), indicating that not every *rpsO* mRNA was loaded with a ribosome under our assayed condition.

**Figure 5:**
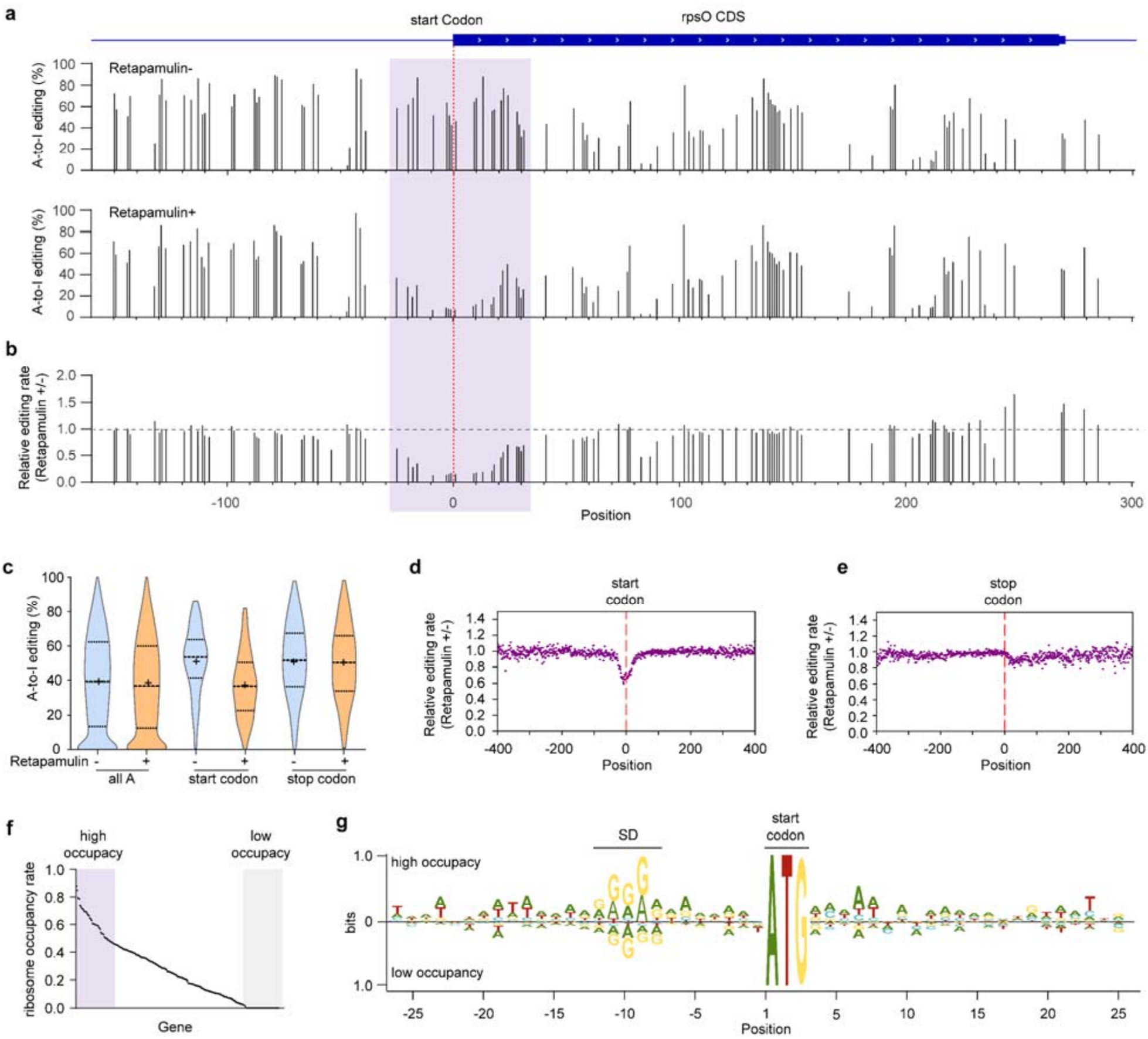
RADAR-mediated ribosome profiling in the *E. coli* transcriptome. **a**. RADAR reactivity profiles across the *rpsO* mRNA in retapamulin-treated (+) and untreated (–) conditions. **b**. Fold changes of RADAR reactivity across the *rpsO* mRNA in the presence and absence of retapamulin. The red dashed line indicates the start codon, while the light purple shading denotes the ribosome-protected region. **c**. Violin plots comparing RADAR reactivity across the transcriptome, at start codons, and at stop codons. Dashed lines denote the median and quartiles; the plus sign (+) marks the mean. **d**. Metagene analysis of relative reactivity around the start codon in the presence and absence of retapamulin. The red dashed line indicates the start codon. **e**. Metagene analysis of relative reactivity around the stop codon in the presence and absence of retapamulin. The red dashed line indicates the stop codon. **f.** Genes ranked by their ribosome occupancy rates reported by RADAR. **g**. Sequence logos of start codon-flanking regions stratified by ribosome occupancy. High-occupancy genes (top 20%) and low-occupancy genes (bottom 20%) were analyzed. SD indicates the Shine-Dalgarno sequences.

Extending our analysis to the entire transcriptome, we found that global reactivity remained unchanged with or without retapamulin (median: 39.5% vs. 37.4%; **Fig. 5c**), confirming that the drug itself does not skew RADAR profiles. Reactivity at start codons, however, decreased substantially upon retapamulin addition (median: 53.3% vs. 36.6%; **Fig. 5c**), consistent with drug induced arrest of translation initiation. Metagene analysis revealed a pronounced reduction in mRNA accessibility centered precisely at start codons following retapamulin treatment (**Fig. 5d**). The protected region exhibited a Gaussian-shaped profile spanning approximately 40 nucleotides, slightly wider than the 28-30 nt ribosome-protected fragments observed in ribosome-profiling studies^46^. Edge nucleotides experienced weaker protection, likely reflecting incomplete or unstable ribosome loading. On average, accessibility dropped by ∼30% at start codons with retapamulin, indicating that many mRNAs were not ribosome-loaded under our assayed condition and hence remained accessible regardless of retapamulin. While median reactivity remained unchanged at stop codons (51.5% vs. 50.0%; **Fig. 5c**), we observed a modest, retapamulin-induced dip in accessibility immediately downstream (**Fig. 5e**), likely reflecting the polycistronic architecture of bacterial mRNA, where stop codons are often followed by the start codon of a downstream gene.

Ribosome loading frequencies for individual genes, measured as the fractional decrease in accessibility with retapamulin, showed considerable heterogeneity, ranging from 0.88 to near 0 (**Fig. 5f**). When stratified by ribosome occupancy, regions flanking start codons displayed distinct sequence features: low-occupancy genes showed minimal sequence conservation, whereas high-occupancy genes were enriched in As and Ts (**Fig. 5g**). This finding aligns with previous reports that A-rich sequences upstream of the start codon promote translation initiation in bacteria^49^. These A-T-rich sequences may reduce local mRNA structure and facilitate unwinding during ribosome loading, thereby increasing translation initiation efficiency. Importantly, this A-T enrichment is not an artifact of deamination, amplification, or sequencing, as the G-rich Shine-Dalgarno sequences were clearly retained (**Fig. 5g**). Further investigation is required to delineate the mechanistic relationship between sequence composition and ribosome occupancy.

### TadA-derived cytosine deaminases expand RADAR’s nucleotide compatibility

While highly effective for RNA accessibility profiling, adenosine deaminase-based RADAR remains constrained by its ability to generate reactivity signals only at A sites. We next sought to extend RADAR to C-to-U editing (**Supplementary Fig. 10a**), leveraging hyperactive cytosine deaminases. While many naturally occurring cytosine deaminases act robustly on DNA^50, 51^, their activity on RNA is often much lower. Recently, we and others identified TadA variants that accept C^52–56^. As TadA is naturally a tRNA deaminase^57, 58^, we hypothesized that some of these TadA-derived cytosine deaminases, despite being optimized for DNA, might catalyze C-to-U conversion in RNA and thereby expand RADAR’s nucleotide compatibility.

We first evaluated the catalytic properties of TadA_C_3.1, a TadA-derived cytosine deaminase we isolated by directed evolution^56^, at CRISPR-specified mRNA in HEK293T cells^19^. We fused TadA_C_3.1 to nuclease-deficient RfxCas13d (dRfxCas13d)^59^ and directed the fusion protein to the *EZH2* mRNA (**Supplementary Fig. 10b)**. While rAPOBEC1 and evoCDA1^60^, two highly active cytosine deaminases widely used for DNA base editing^61^, showed only low or modest C-to-U editing (up to 4.1% and 0.4%), TadA_C_3.1 delivered markedly higher editing (up to 15.5%; **Supplementary Fig. 10c**).

Encouraged by these results, we applied TadA_C_3.1, alongside two additional TadA variants engineered to act on C, TadA_C_1.1 and TadA_C_(ACA)^56^, to 240 PDB-documented RNAs. All three variants clearly differentiated paired and unpaired Cs, with TadA_C_(ACA) yielding the strongest signals (mean: 1.3% at unpaired Cs; **Supplementary Fig. 10d-f**). Although C-targeting RADAR generates weaker signals than its A-targeting counterpart, these results establish feasibility and highlight opportunities for further protein engineering. Next-generation RADAR may target both A and C for high-resolution accessibility profiling.

## Discussion

In summary, we present RADAR, a deaminase-based platform for efficient and scalable RNA accessibility profiling both *in vitro* and in live cells. Compared to widely used chemical probing methods, RADAR leverages an enzymatic process that operates under mild reaction conditions, requires far lower reagent concentrations, and generates dense mutation signatures fully compatible with RT.

RADAR offers three key advantages. First, by preserving RNA integrity and generating dense, RT-compatible signatures, RADAR reduces sequencing demand for structural probing by orders of magnitude, making large-scale experiments practical. We note that although deep learning algorithms have been developed for RNA structure prediction^62–64^, their performance is limited by the lack of comprehensive training sets^65^, a bottleneck that RADAR is well positioned to overcome. Increased RT efficiency and signal density also allow lower RNA input, benefiting applications with scarce material such as primary cells or patient samples. Moreover, like chemical probing, RADAR captures RNA conformational heterogeneity, but it requires far fewer reads to resolve distinct structural states.

Second, RADAR integrates multiple layers of RNA biology, including RNA abundance, modification (m^6^A), folding, and RBP engagement, into a single dataset. We demonstrate RADAR’s sensitivity to RBPs using MS2-MCP interactions in human cells and mRNA-ribosome interactions *in vitro*. This framework can readily extend to endogenous RBPs and, ultimately, to RBP networks. The integrated capability is especially powerful in live cells, where RNA folding and RBP engagement are highly dynamic and interdependent. An RNA accessibility atlas established using RADAR, similar to chromatin accessibility maps by ATAC-seq^66^, could unveil hidden underpinnings of RNA-centric regulation.

Third, RADAR is compatible with long-read sequencing^67^. Because the deaminase does not fragment RNA and retains co-occurring signatures on single molecules (**Supplementary Fig. 11**), RADAR can, in principle, resolve long-range crosstalk among RNA structure, modification states, and RBP binding. This single-molecule resolution could unlock applications currently out of reach, such as ribosome profiling on intact transcripts to reveal heterogeneity in ribosome loading and collision^68^.

Although TadA8r restricts RADAR to A sites, we demonstrate that C-targeting RADAR is readily achievable using TadA-derived cytosine deaminases. Further protein engineering should increase their catalytic efficiency and enable simultaneous reactivity profiling at both A and C^69^. A second area for development is computational: existing analysis pipelines are designed for DMS or SHAPE chemistries and do not fully accommodate RADAR’s enzymatic signatures. Although TadA8r shows minimal context dependence^23^, additional normalization within individual NAN contexts should yield more quantitative reactivity profiles. While DRACO can readily resolve multiple structural states from RADAR data, RADAR-specific models will likely provide more accurate and informative structural interpretations. Finally, transcriptome-wide probing in live cells will require robust, pulse deaminase expression. Alternatively, direct deaminase delivery using mild cell-permeabilizing reagents may facilitate live-cell probing without sustained expression. Collectively, RADAR enables accessibility profiling with minimal sequencing, providing a scalable path to dissecting RNA-centric regulation.

## Acknowledgements

This work was completed in part with computing resources provided by the University of Chicago Research Computing Center. **Funding**: This work was supported by the National Institutes of Health (1R21EB03249 to W.T. and R35GM122579 to R.D.) and Howard Hughes Medical Institute (to R.D.). W.T. is supported by the Searle Scholars Program (SSP-2021-113), the Cancer Research Foundation Young Investigator Program, the American Cancer Society (RSG-22-043-01-ET), and the David & Lucile Packard Foundation (2022-74685).

## Author contributions

H.Y. and W.T. conceived the project and designed the experiments. H.Y. conducted the majority of experiments and analyzed all data. Y.W. purified TadA variants. H.Y., W.K., and R.D. carried out experiments on PDB RNAs. W.T. supervised the study. H.Y., and W.T. wrote the manuscript with input from other authors.

## Competing interests

A patent application has been filed on RADAR by the University of Chicago. Authors declare no other competing interests.

## Methods

### Plasmid construction

Oligonucleotides were ordered from Integrated DNA Technologies (IDT). Sources of DNA fragments are listed in **Supplementary Table 1**. Gene fragments were generated using Phusion U DNA polymerase (Thermo Scientific, F555L) and assembled by USER assembly (New England Biolabs, M5505L) following manufactures’ protocols. DH5-alpha competent cells (New England Biolabs, C2992I) were used for cloning. TadA8r, TadA_C_1.1, and TadA_C_3.1 were cloned into the pET28a vector, each with an N-terminal hexahistidine tag and MBP tag, separated by a tobacco etch virus (TEV) protease cleavage site. TadA_C_(ACA) was cloned into the pET28a vector with an N-terminal hexahistidine tag only. dCas13d-deaminase and MCP-deaminase fusions, along with the MS2 RNA reporter, are expressed using a cytomegalovirus (CMV) promotor. Cas13d guide RNAs are expressed under a U6 promoter. All plasmids were verified by Sanger sequencing (Azenta Life Science).

### Protein expression and purification

TadA8r, TadA_C_1.1, and TadA_C_3.1 were overexpressed and purified following previously reported protocols^18, 56^. Briefly, expression plasmids were transformed into *E. coli* BL21 Rosetta (DE3) competent cells. A single colony was inoculated into LB medium, supplemented with 50 µg/mL kanamycin and 32 µg/mL chloramphenicol, as a starter culture and grown for approximately 6 hours (37 °C, 220 rpm). The starter culture was then diluted at a 1:100 ratio using fresh LB medium. Once the OD at 600 nm (OD_600_) reached ∼0.6, the culture was cooled on ice, and protein overexpression was induced by 0.1 mM isopropyl β-D-1-thiogalactopyranoside (IPTG). Bacteria were cultured for an additional 20 hours (16 °C, 220 rpm) before harvesting by centrifugation.

Cell pellets were lysed by sonication in lysis buffer (50 mM Tris, 500 mM NaCl, 10 mM 2-mercaptoethanol, and 10% (v:v) glycerol; pH 7.5) for 10 minutes (10 s on, 10 s off) on ice. Cell debris was removed by centrifugation at 4 °C (23,000× g). The supernatant was loaded onto a Ni-NTA Superflow Cartridge (QIAGEN) supplemented with 40 mM imidazole. Bound protein was washed with 30 mL of lysis buffer containing 65 mM imidazole and then eluted with a gradient of imidazole, from 65 mM to 500 mM, in lysis buffer. The eluted protein (approximately 15 mL) was incubated in dialysis buffer (50 mM Tris, 200 mM NaCl, 10 mM 2-mercaptoethanol, and 10% (v:v) glycerol; pH 7.5) supplemented with approximately 2 mM TEV protease at 4 °C overnight with gentle swirling. After cleavage, the mixture was diluted to a final NaCl concentration of 50 mM. Ion exchange chromatography was conducted using an UNOsphere S column (BioRad). The bound protein was washed with ion exchange buffer (50 mM Tris, 200 mM NaCl, 10 mM 2-mercaptoethanol, and 10% (v:v) glycerol; pH 7.5), and eluted with a NaCl gradient from 200 mM to 1 M in the same buffer. The eluted protein was then concentrated and loaded onto a size-exclusion column (Enrich SEC 650 10 × 300 mm; BioRad). Fractions containing the desired protein were collected, exchanged into storage buffer (25 mM Tris, 250 mM NaCl, and 10% glycerol; pH 7.5), and concentrated to 200 µM. The purified protein was stored at –80 °C.

TadA_C_(ACA) was overexpressed and purified using the same protocol skipping dialysis, tag removal, and ion-exchange steps.

### *In vitro* transcription and RNA purification

FLuc mRNA was obtained from TriLink (catalog no. L-7602) and used directly without purification. The MS2 variants, TPP riboswitch, guanine riboswitch, PDB RNA pool, and *dhfr* mRNA were synthesized by *in vitro* transcription using the HiScribe T7 High Yield RNA Synthesis Kit (New England Biolabs). DNA templates for the MS2 variants, TPP riboswitch, and guanine riboswitch were generated by primer extension with Q5 High-Fidelity DNA Polymerase (New England Biolabs) using primers listed in **Supplementary Table 2**. RNA sequences are provided in **Supplementary Table 3.** DNA products were purified using the DNA Clean & Concentrator kit (Zymo Research). The PURExpress control plasmid (New England Biolabs) was used as template for *dhfr in vitro* transcription. The DNA templates for the PDB RNA pool were prepared previously^39^.

For each 20 µL *in vitro* transcription reaction, 500 ng of purified DNA template was used according to the manufacturer’s protocol. Reactions were incubated at 37 °C for 24 hours, with the exception of the *dhfr* mRNA reaction, which was incubated for 2 hours. Following *in vitro* transcription, the DNA template was digested with DNase I (New England Biolabs). RNA was subsequently purified using the RNA Clean & Concentrator kit (Zymo Research).

### *In vitro* folding and deamination of the MS2 RNA

All five MS2 RNA variants (40 ng each; 3.5 µL total volume) were combined with 3 µL of bicine (500 mM, pH 8.5) and 0.5 µL of KCl (2 M). The mixture was denatured at 90 °C for 3 min. Following denaturation, 1 µL of MgCl₂ (100 mM) was added, and the solution was incubated at 50 °C for 30 min to promote RNA folding. Subsequently, 1 µL of DL-dithiothreitol (DTT, 20 mM) and 1 µL of TadA8r enzyme (200 µM) were added to initiate the deamination reaction. The reaction was incubated at 37 °C for 1 h. RNA was then purified using an RNA Clean & Concentrator kit (Zymo Research).

Purified RNA (30 ng) was reverse transcribed using the GoScript reverse transcriptase (Promega) according to the manufacturer’s protocol. The resulting cDNA was amplified and barcoded in a two-step PCR using Q5 DNA polymerase (New England Biolabs). Primer sequences are listed in **Supplementary Table 4**. Final PCR products were gel-purified and sequenced on an Illumina NextSeq 2000 platform.

Sequencing Reads were sorted using Python and aligned to the reference with HISAT-3N^71^. Editing rates were quantified using nucleotide counts at specified positions reported by hisat-3n-table.

### *In vitro* assembly and modification of riboswitches

Riboswitch RNA (20 ng in 2.5 µL) was combined with 3 µL of bicine (500 mM, pH 8.5) and 0.5 µL of KCl (2 M). The mixture was denatured at 90 °C for 3 min. Following denaturation, 1 µL of MgCl₂ (100 mM) and 1 µL of water (as control) or ligand were added: thiamine pyrophosphate (TPP, 100 µM) for the TPP riboswitch or guanine (10 µM) for the guanine riboswitch. The solution was incubated at 50 °C for 30 min to promote RNA folding. Chemical or enzymatic probing was performed using one of the following protocols:

1. **TadA8r-mediated enzymatic probing:** To the folding mixture, 1 µL of DTT (20 mM) and 1 µL of TadA8r (200 µM) were added. The reaction was incubated at 37 °C for 1 h.
2. **Dimethyl sulfate probing:** To the folding mixture, 1.7 µL of water and 0.3 µL of dimethyl sulfate were added. The reaction was incubated at room temperature for 10 min and then quenched with 10 µL of β-mercaptoethanol.
3. **2A3 probing:** To the folding mixture, 2.5 µL of 2A3 (400 mM in DMSO) was added. The reaction was incubated at room temperature for 15 min.

Following incubation, RNA was purified using an RNA Clean & Concentrator kit (Zymo Research). Purified RNA was reverse transcribed using the Induro Reverse Transcriptase (New England Biolabs) according to the manufacturer’s protocol. The resulting cDNA was amplified and barcoded in a two-step PCR using Q5 High-Fidelity DNA Polymerase (New England Biolabs). Final PCR products were gel-purified and sequenced on an Illumina NextSeq 2000 platform.

Sequencing reads were aligned to reference sequences using BWA-MEM^72^. Nucleotide counts at target positions were extracted with pysamstats. To deconvolute conformations of the TPP riboswitch, BAM files were randomly shuffled and subsampled using SAMtools^73^. Files from different conditions were then combined in specified stoichiometric ratios. The pooled BAM file was analyzed with the rf-count tool^74^ to generate mutation matrix (MM) files (parameters for RADAR: -m -mm -om A2G -na -ni -md 3; DMS-MaP: -m -mm -om A:N,C:N -na -ni -md 3; SHAPE-MaP: -m -mm -na -ni -md 3). MM files were processed with DRACO^12^ for mutation profile deconvolution (parameters: --allNonInformativeToOne --minClusterFraction 0.05 --nonInformativeToSurround --absWinLen 100). Resulting mutation profiles were extracted from JSON files and plotted using Python.

### RADAR analysis of 240 PDB RNAs

The PDB RNA pool was processed as described above for the MS2 RNA with the reaction scaled to 2 µg of RNA. Purified RNA was made into sequencing libraries as follows (**Supplementary Figure 5**):

1. A single-stranded DNA adaptor (5’-NNNNNNAGATCGGAAGAGCACACGTCTG-3SpC3, IDT) was 5’-adenylated using Mth RNA ligase (New England Biolabs) according to the manufacturer’s protocol and purified with an Oligo Clean & Concentrator kit (Zymo Research).
2. Purified RNA (300 ng) was ligated to the 5’-adenylated adaptor using T4 RNA ligase 2, truncated KQ (New England Biolabs), following the manufacturer’s instructions. Ligated RNA was subsequently purified using RNAClean XP beads (Beckman Coulter).
3. Reverse transcription was performed with the Induro reverse transcriptase (New England Biolabs) using 150 ng of RNA and a primer complementary to the adaptor sequence (**Supplementary Table 4**). The resulting cDNA was resolved by 8% urea-PAGE gel electrophoresis and extracted with a ZR small-RNA PAGE Recovery Kit (Zymo Research). cDNA was then amplified in a two-step PCR using Q5 High-Fidelity DNA Polymerase (New England Biolabs) to append sequencing barcodes. Final libraries were sequenced on an Illumina NextSeq 2000 platform.

RADAR sequencing reads were trimmed to remove the degenerate sequence from Read 1 and the cDNA adapter from Read 2. DMS-MaP and SHAPE-MaP data (obtained from the Sequence Read Archive, accession: SRX23683134) were trimmed to remove a 12-nt barcode from Read 1. All reads were aligned with Bowtie2^75^. The BAM file was processed with rf-count^74^ to generate a read count (RC) file, followed by background subtraction with rf-norm (parameter for A-targeting: -sm 3 -r -rb A -D 3 -n 10 -mu 0.05; C-targeting: -sm 3 -r -rb C -D 3 -n 10 -mu 0.05). RNA base-pairing status was extracted from PDB files using x3dna-dssr^76^. Secondary structure arc plots were generated with VARNA^70^.

### RADAR analysis of ribosome footprints on *dhfr* mRNA

The *dhfr* mRNA (300 ng in 6.5 µL) was incubated at 95 °C for 2 minutes and on ice for 2 minutes. The denatured mRNA was combined with a premixed solution containing solution A (10 µL) and solution B (7.5 µL) from the PURExpress In Vitro Protein Synthesis Kit (New England Biolabs), along with SUPERase·In RNase Inhibitor (1 µL, Invitrogen). The resulting mixture was incubated at 37 °C for 15 minutes. Following this, either retapamulin (1.25 µL of a 100 µg/µL solution in DMSO) or DMSO alone (1.25 µL, as a control) was added. The reaction was incubated for an additional hour at 37 °C. Subsequently, a 0.4 µL aliquot of the *in vitro* translation reaction was used for a 10 µL RADAR reaction. The reaction contained Tris·HCl (50 mM, pH 7.5), DTT (4 mM), glycerol (10%), MgCl₂ (10 mM), EDTA (2 mM), digitonin (0.025%), SUPERase·In RNase Inhibitor (1 µL), and TadA8r (20 µM). The mixture was incubated at 37 °C for 1 hour. For experiments investigating the effects of MgCl₂ concentration or temperature, these conditions were adjusted accordingly. Finally, total RNA was extracted using the Trizol reagent and reverse transcribed with the GoScript reverse transcriptase. The resulting cDNA was amplified with Q5 High-Fidelity DNA Polymerase. The editing efficiency was then analyzed by EditR^77^ using Sanger sequencing traces.

### RADAR-mediated ribosome profiling in *E coli* transcriptome

DH5-alpha cells were cultured in 4 mL of LB medium to an OD_600_ of 0.6. Total RNA was extracted using the Trizol reagent and treated with DNase I, followed by purification using an RNA clean & concentrator kit. The extracted RNA (1 µg) was processed with the NEBNext rRNA Depletion Kit (Bacteria, New England Biolabs) to remove ribosomal RNA. The resulting rRNA-depleted sample was subjected to *in vitro* translation and RADAR as described for the *dhfr* mRNA.

Following the reaction, total RNA was isolated with the Trizol reagent, and ribosomal RNA was depleted again using the NEBNext rRNA Depletion Kit. Finally, sequencing libraries were constructed from the RNA sample using the NEBNext Ultra II Directional RNA Library Prep Kit (New England Biolabs), following the manufacturer’s protocol, and sequenced on an Illumina NextSeq 2000 platform.

Reads were trimmed to remove Illumina adapters and aligned to the NCBI genome assembly GCF_000005845.2 using HISAT-3N^71^. Aligned reads were deduplicated with SAMtools^73^. Mutation rates were calculated from nucleotide counts obtained via hisat-3n-table. Sites with coverage ≥10 were included in this analysis. Ribosome occupancy in the presence of retapamulin was defined as (1 – R), where R is the editing rate at the start codon with retapamulin divided by the editing rate without the drug. Sequence logos were generated using Skylign^78^.

### Cell culture

HEK293T cells were maintained in Dulbecco’s Modified Eagle Medium (DMEM) supplemented with 10% fetal bovine serum (Corning). The culture medium contained high glucose, sodium pyruvate, and L-Glutamine. Cells were cultured at 37 °C in 5% CO_2_ and passaged regularly at approximately 80% confluence.

### Deaminase-mediated editing of the MS2 RNA in cells

HEK293T cells were seeded in a 96-well plate 16 hours prior to transfection to achieve approximately 70% confluence. Transfection was performed using Lipofectamine 2000 (Invitrogen). To prepare samples for transfection, 100 ng of the MS2 RNA reporter plasmid and 100 ng of the deaminase expression plasmid were diluted in 25 µL of Opti-MEM. Separately, 0.5 µL of Lipofectamine 2000 was diluted in 25 µL of Opti-MEM. The diluted DNA and Lipofectamine 2000 were combined, incubated at room temperature for 20 minutes, and the resulting complex was added to each well. Following transfection, cells were incubated for an additional 28 hours. Total RNA was then extracted using the TRIzol reagent (Invitrogen), followed by DNase I (New England Biolabs) treatment. cDNA was synthesized from 100 ng of RNA using the GoScript reverse transcriptase (Promega). A two-step PCR was performed to install Illumina sequencing adaptors and barcodes. All primer sequences are provided in **Supplementary Table 2**. The pooled library was gel-purified and sequenced on an Illumina MiSeq platform. Sequencing reads were aligned to references using BWA-MEM^72^. Nucleotide counts at target positions were extracted with pysamstats.

### Cytosine deaminase-mediated editing of endogenous *EZH2* mRNA

HEK293T cells were seeded in a 24-well plate 22 hours prior to transfection to reach ∼70% confluence. Transfection was conducted using the jetOPTIMUS DNA transfection reagent (Polyplus). Specifically, a complex containing 300 ng of editor plasmid, 600 ng of gRNA expression plasmid, and 0.9 µL of jetOPTIMUS reagent was prepared in 62.5 µL of jetOPTIMUS buffer according to the manufacturer’s protocol and added to each well. Total RNA was extracted using the Direct-zol RNA Microprep Kit (Zymo Research) 48-hour post-transfection. cDNA was synthesized and amplified to prepare NGS libraries as described above. Primer sequences for cDNA amplification are listed in **Supplementary Table 2**. Sequencing reads were aligned to references using BWA-MEM^72^. Nucleotide counts at target positions were extracted with pysamstats to calculate editing rates.

## Statistical analysis

Unpaired Student′s t-tests (two tailed) were used to compare samples (GraphPad Prism 9.0). **** *P* ≤ 0.0001. Investigators were not blinded to experimental conditions or outcome assessments.

## Data availability

The *E. coli* reference genome GCF_000005845.2 is available through NCBI (https://www.ncbi.nlm.nih.gov/datasets/genome/GCF_000005845.2/). PDB RNA references are available at: https://stacks.stanford.edu/file/sg697rz2807/Positives240_UBR_output/Positives240_LibrarySequence/Positives240-2000.tsv.fa. All RNA-seq data have been deposited to the National Center for Biotechnology Information Sequence Read Archive under accession number PRJNA1391898. Reviewer link: https://dataview.ncbi.nlm.nih.gov/object/PRJNA1391898?reviewer=2eq9htgqag8b436oei5mtao2ll

## Code availability

A complete list of software used for data analysis is available in the Nature Research Reporting Summary.

## Methods-only references

