## Supplementary Material for "Evolved Deaminase-Assisted Enzymatic Probing Reveals RNA Accessibility Landscapes at Scale"

[*] To whom correspondence should be addressed: weixintang@uchicago.edu.

**Supplementary Figures 1-11**

**Supplementary Tables 1-4**

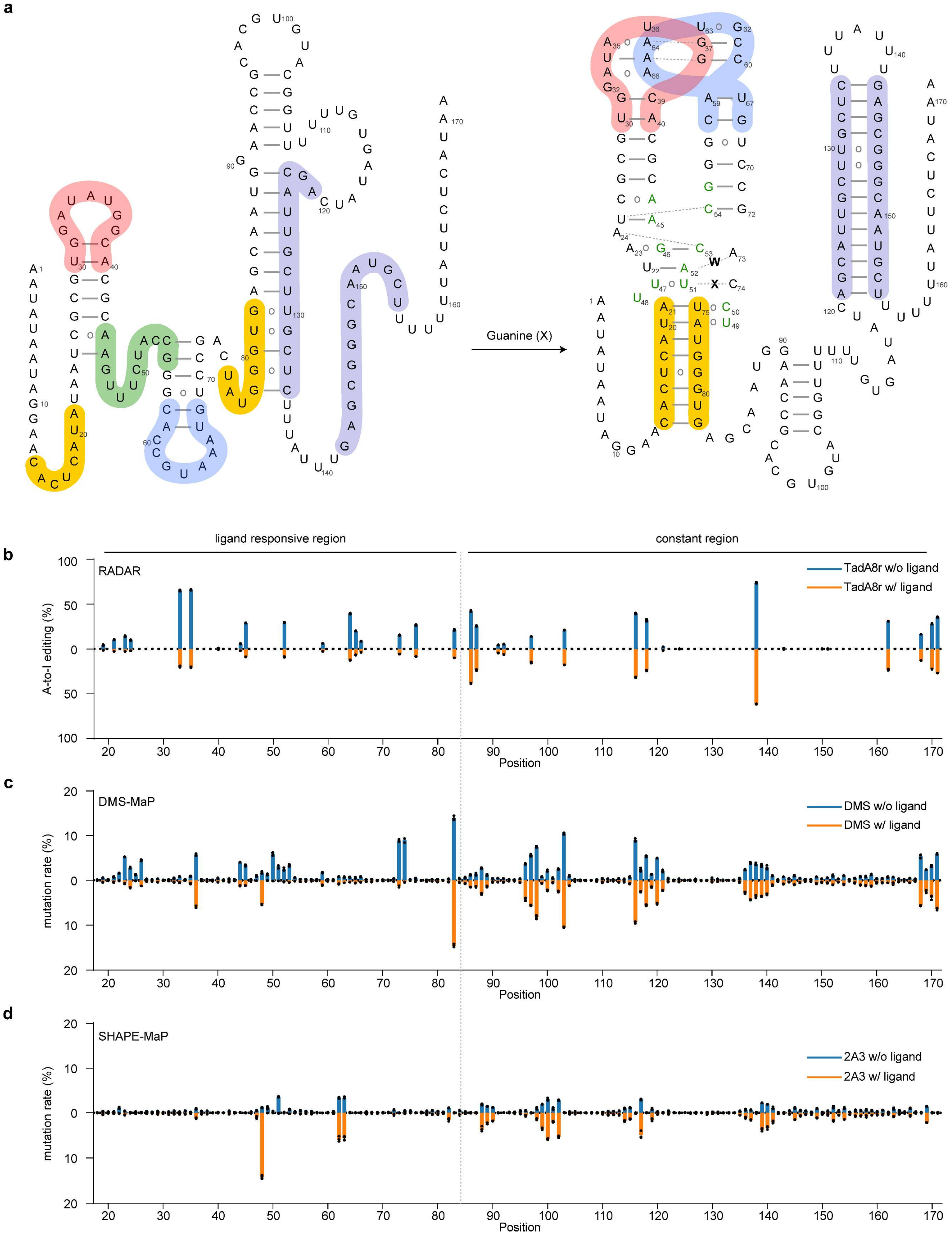

a
Guanine (X)
W
X
b
ligand responsive region
constant region
RADAR
A-to-I editing (%)
TadA8r w/o ligand
TadA8r w/ ligand
100
50
0
50
100
20 30 40 50 60 70 80 90 100 110 120 130 140 150 160 170
Position
c
DMS-MaP
mutation rate (%)
DMS w/o ligand
DMS w/ ligand
20
10
0
10
20
20 30 40 50 60 70 80 90 100 110 120 130 140 150 160 170
Position
d
SHAPE-MaP
mutation rate (%)
2A3 w/o ligand
2A3 w/ ligand
20
10
0
10
20
20 30 40 50 60 70 80 90 100 110 120 130 140 150 160 170
Position

**Supplementary Figure 1 | RADAR captures tertiary structure formation in the guanine riboswitch. a.** Structural rearrangement of the guanine riboswitch upon ligand binding. Reproduced from ref.[1]. **b-d.** Mutation rates across the guanine riboswitch RNA reported by RADAR (**b**), DMS-MaP (**c**), and SHAPE-MaP (**d**) in the presence and absence of guanine. Data are presented as mean ± s.d. with three biological replicates.

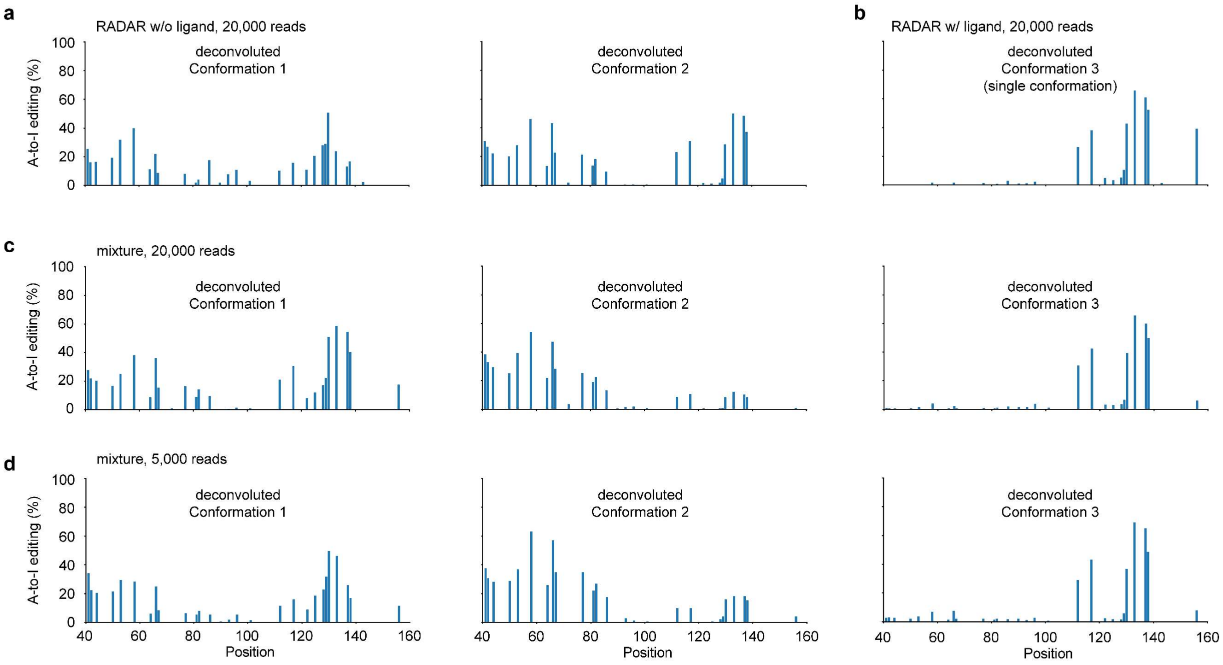

**Supplementary Figure 2 | DRACO deconvolution of coexisting RNA conformations using RADAR data. a-b**. DRACO-deconvoluted profiles for the TPP riboswitch in the absence (**a**) and presence (**b**) of the ligand. **c-d.** Profiles deconvoluted from the pooled population (70% w/ ligand, 30% w/o ligand) using 20,000 (**c**) and 5,000 (**d**) reads.

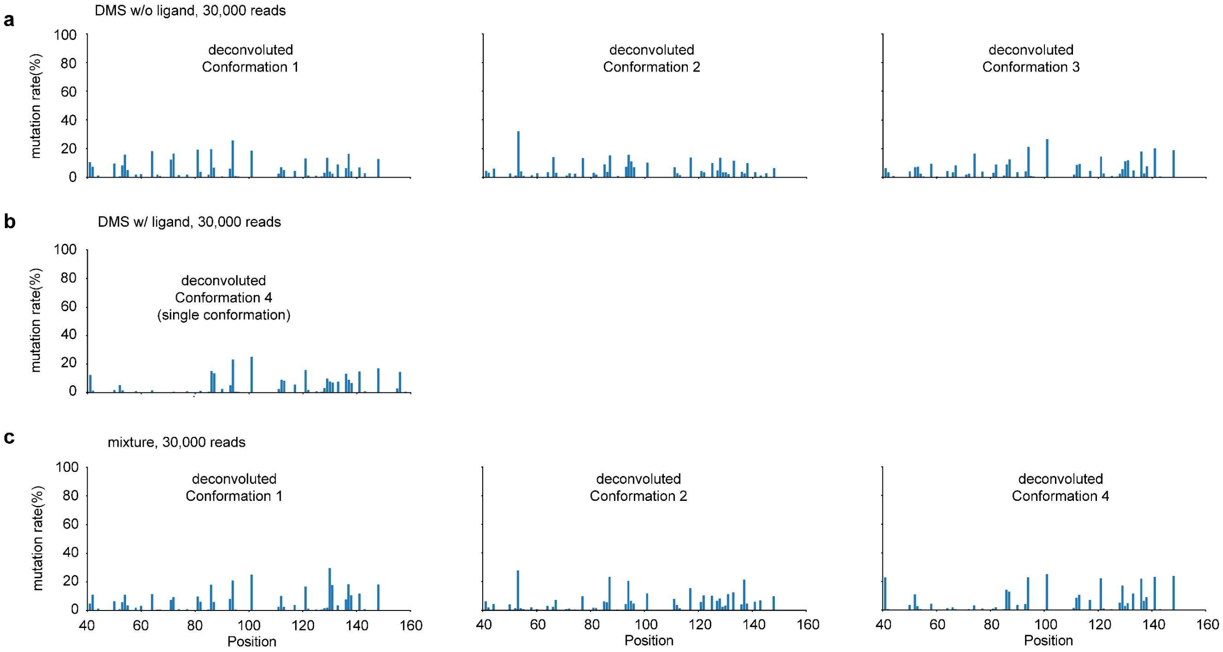

**Supplementary Figure 3 | DRACO deconvolution of coexisting RNA conformations using DMS-MaP data. a-b**. DRACO-deconvoluted DMS-MaP profiles for the TPP riboswitch in the absence (**a**) and presence (**b**) of the ligand. **c.** Profiles deconvoluted from the pooled population (70% w/ ligand, 30% w/o ligand) using 30,000 reads.

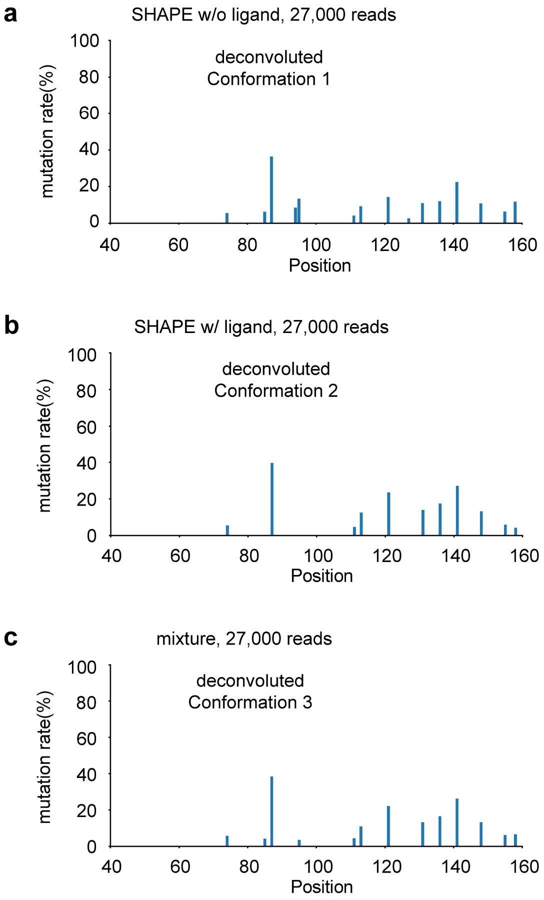

**Supplementary Figure 4 | DRACO deconvolution of coexisting RNA conformations using SHAPE-MaP data. a-b**. DRACO-deconvoluted SHAPE-MaP profiles for the TPP riboswitch in the absence (**a**) and presence (**b**) of the ligand. **c.** Profiles deconvoluted from the pooled population (70% w/ ligand, 30% w/o ligand) using 30,000 reads.

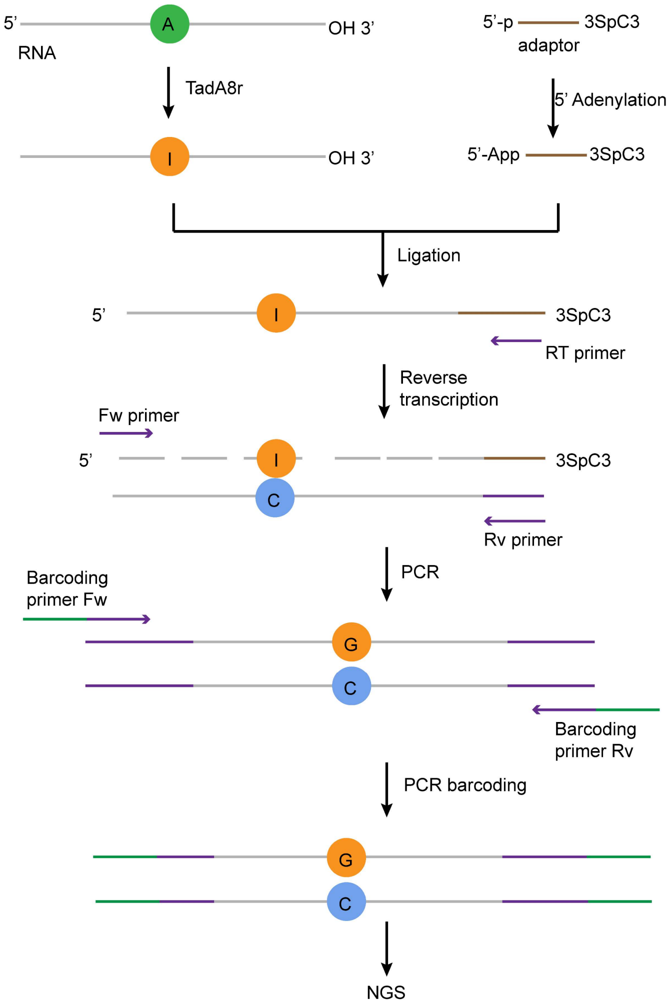

**Supplementary Figure 5 | Workflow for high-throughput RADAR profiling of PDB-documented RNAs.**

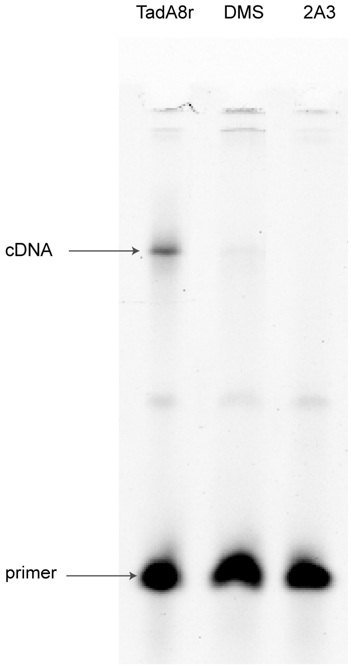

**Supplementary Figure 6 | Reverse transcription efficiency of RNAs treated with TadA8r, DMS, or 2A3.**

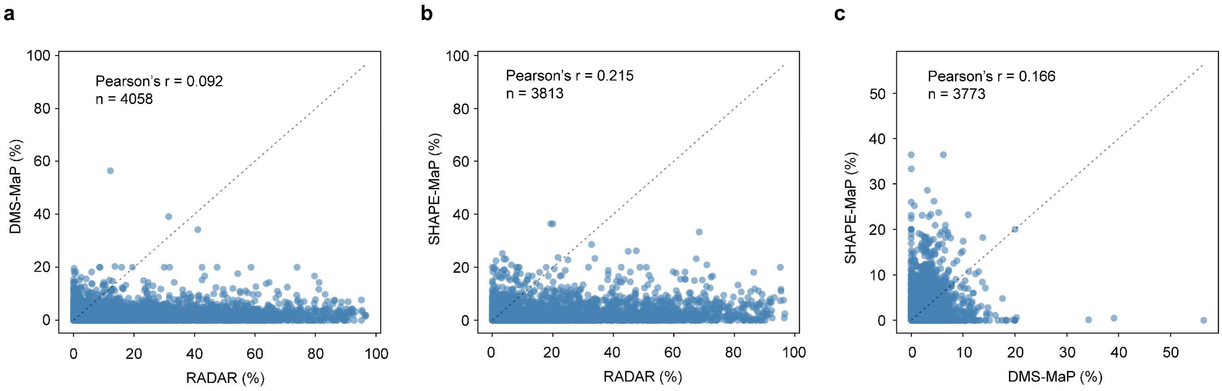

**Supplementary Figure 7 | Correlation analysis of mutation rates between RADAR and DMS-MaP (a), RADAR and SHAPE-MaP (b), and DMS-MaP and SHAPE-MaP (c).**

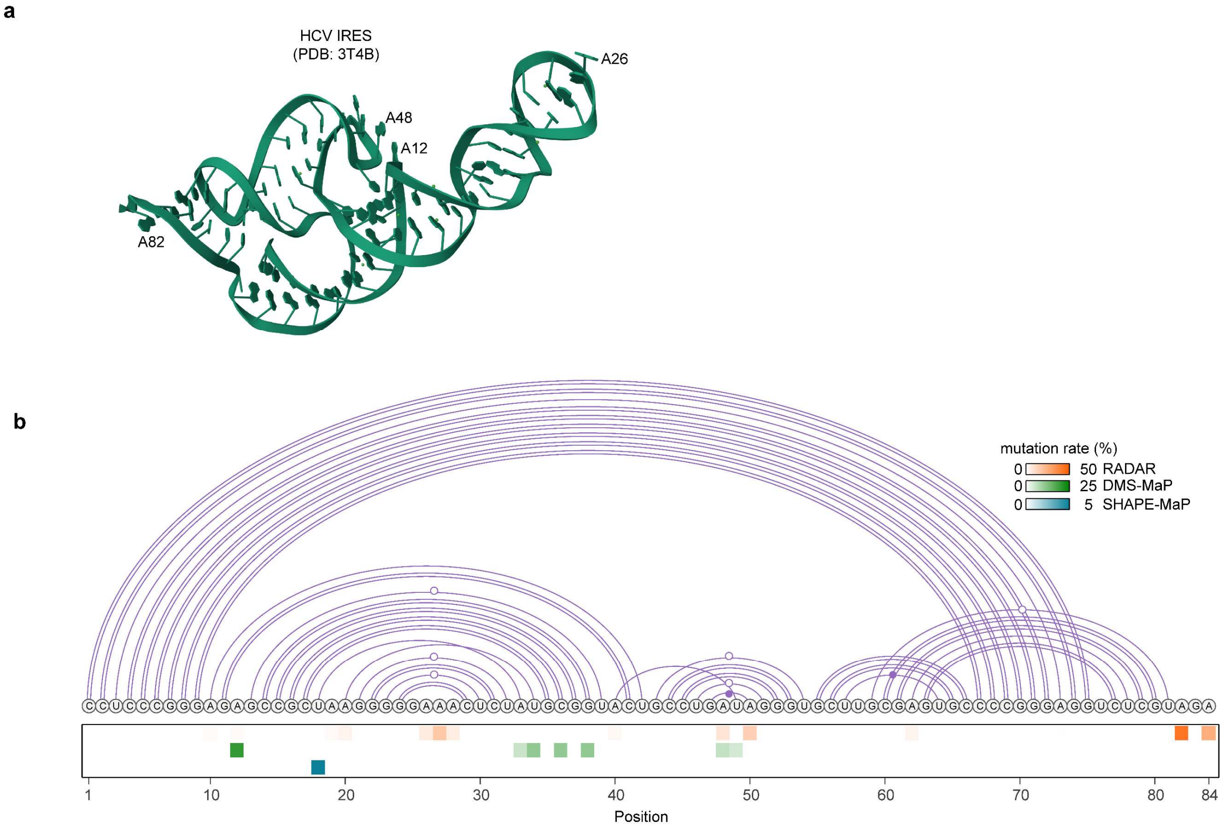

**Supplementary Figure 8 | Structural profiling of the hepatitis C IRES pseudoknot domain by RADAR, DMS-MaP, and SHAPE-MaP**. **a.** Crystal structure of the hepatitis C IRES pseudoknot domain (PDB: 3T4B). As in accessible loops are annotated. **b.** Mutation rates across the hepatitis C IRES pseudoknot domain reported by RADAR, DMS-MaP, and SHAPE-MaP. RNA secondary structures are annotated using an arc diagram (produced with VARNA). Arcs alone, arcs with a holo dot, and arcs with a solid dot indicate Waston-Crick base pairs, wobble base pairs, and non-canonical base interactions, respectively. Heatmaps represent data averaged from two biological replicates for RADAR and from single replicates for DMS and SHAPE.

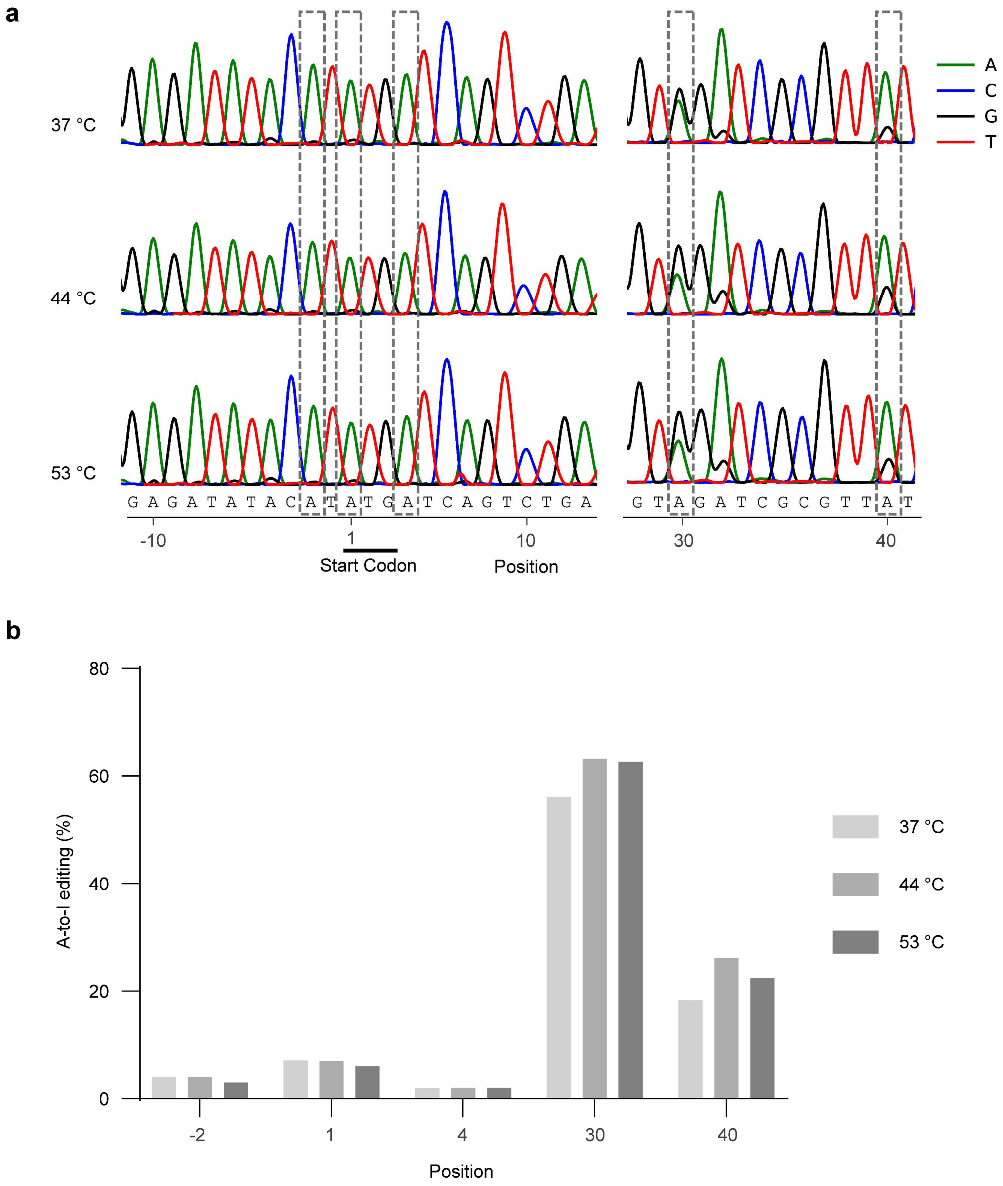

**Supplementary Figure 9 | RADAR profiling of ribosome-mRNA interactions at elevated temperatures. a.** Sanger sequencing traces of cDNA synthesized from TadA8r-treated *dhfr* mRNA. Treatment was conducted in the presence of retapamulin at different temperatures. **b.** Quantified mutation rates at A sites surrounding the *dhfr* start codon. A–2, A1, and A4 are shielded by ribosomes arrested at the start codon, whereas A30 and A40 are exposed. Two panels are derived from the same RADAR experiment.

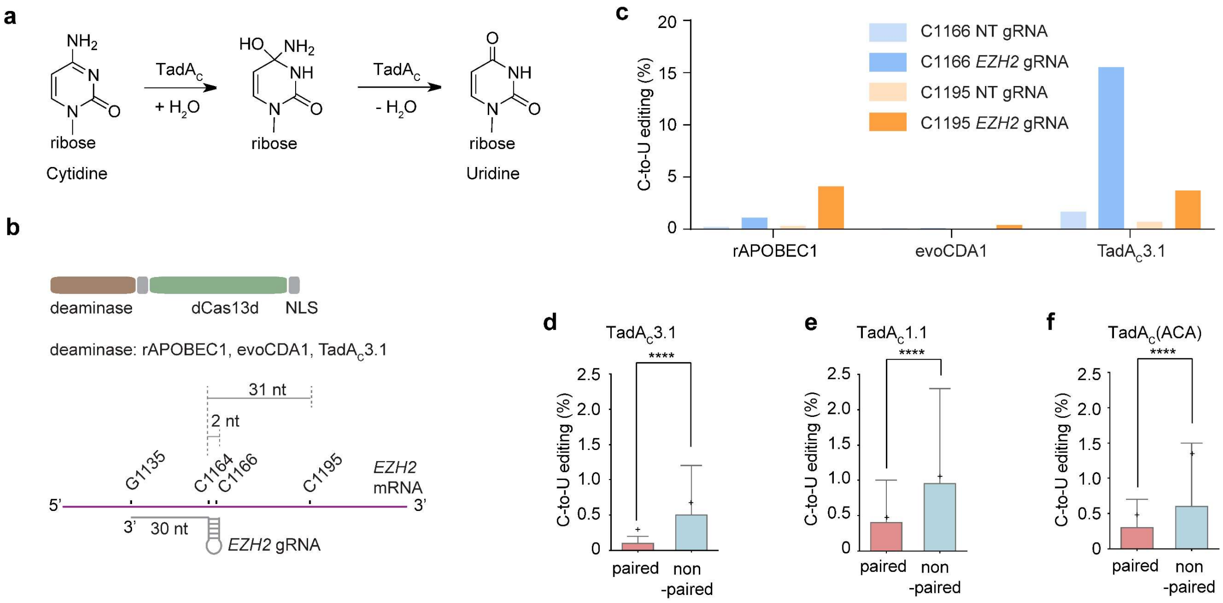

**Supplementary Figure 10 | High-throughput RNA accessibility profiling by C-targeting RADAR.** **a.** Schematic of $TadA_C$-catalyzed cytidine deamination. **b.** Architectures of deaminase-dCas13 fusion proteins and schematic of the *EZH2* mRNA showing the guide RNA-(gRNA-) binding site and surrounding editable Cs. **c.** C-to-U editing at *EZH2*-C1166 and C1195 by deaminases-dCas13d fusions in HEK293T cells. A non-targeting guide RNA (NT gRNA) was used as a control. **d-f.** RARAR reactivity of paired and unpaired Cs reported by $TadA_C$3.1 (**d**), $TadA_C$1.1 (**e**), and $TadA_C$(ACA) (**f**). Nucleotide pairing status was determined using PDB structures. Box plots denote the median (center line) and first and third quartiles (box bounds), with whiskers extending to $\pm 1.5\times$ interquartile range. The plus sign (+) indicates the mean. Statistical analysis was conducted using a two-tailed Student's t-test (****: $P < 0.0001$).

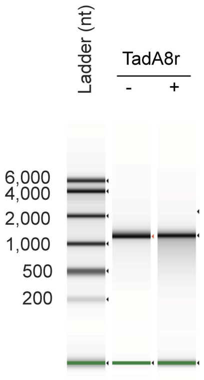

**Supplementary Figure 11 | mRNA integrity following the RADAR workflow.** Model mRNA (FLuc mRNA, 1922 nt) was processed by TadA8r. mRNA integrity was assessed using capillary electrophoresis.

**Supplementary Table 1** | Sources of gene fragments and plasmids.

| Gene | Source |
| --- | --- |
| MCP | Addgene #61764 |
| MS2 RNA | Addgene #61762 |
| rAPOBEC1-dCas13d | ref[2] |
| evoCDA1-dCas13d | ref[2] |
| *EZH2*-targeting Cas13d gRNA | Addgene #219655 |
| TadA8r | Addgene #208318 |
| TadA8e | Addgene #219545 |
| $TadA_C$(ACA) | ref[3] |
| $TadA_C1.1$ | ref[3] |
| $TadA_C3.1$ | ref[3] |

**Supplementary Table 2** | Sequences of primers for *in vitro* transcription template preparation.

| RNA | Forward | Reverse | Template | Note |
|---|---|---|---|---|
| MS2 | TCCAGGTCGA<br>ATCTTCAAAC<br>GACGACGATC<br>ACGCGTCGCT<br>CCAGTATTCC<br>AGGGTTC | AAAGGAAC<br>GACAAACA<br>ACACTTTGA<br>AGATTCGAC<br>CTGGAGTGA<br>ACCCTGGAA<br>TACTGGAG | None | Step 1:<br>Primer extension to generate PCR template |
| MS2 14_15insU | TCCAGGTCGA<br>ATCTTCAAAC<br>GACGACGATC<br>ACGTCGTCGC<br>TCCAGTATTCC<br>AGGGTTC | | None | |
| MS2 14_15insC | TCCAGGTCGA<br>ATCTTCAAAC<br>GACGACGATC<br>ACGCCGTCGC<br>TCCAGTATTCC<br>AGGGTTC | | None | |
| MS2 17U>C | TCCAGGTCGA<br>ATCTTCAAAC<br>GACGACGATC<br>ACGCGCCGCT<br>CCAGTATTCC<br>AGGGTTC | | None | |
| MS2 17delU | TCCAGGTCGA<br>ATCTTCAAAC<br>GACGACGATC<br>ACGCGCGCTC<br>CAGTATTCCA<br>GGGTTC | | None | |
| All MS2 variants | AAATTAATAC<br>GACTCACTAT<br>AGGGAACGAC<br>TCGAGTAGAG<br>TTCCAGGTCG<br>AATCTTCAAA | | DNA generated from primer extension above | Step 2:<br>IVT template amplification |
| TPP riboswitch | AGATCCGCGG<br>CCGCTAATAC<br>GACTCACTAT<br>AGGCCAAACG | GTGTAACGC<br>GTGCGCAG<br>A | *E coli* genomic DNA | |

| | | | |
|---|---|---|---|
| | ACTCGGGGTG<br>C | | |
| guanine<br><br>riboswitch | CCGCTAATAC<br>GACTCACTAT<br>AGGGAATATA<br>ATAGGAACAC<br>TCATATAATC | CCATCCTGT<br>CTACCTCCG<br>TTAT | AATATAATAG<br>GAACACTCAT<br>ATAATCGCGT<br>GGATATGGCA<br>CGCAAGTTTC<br>TACCGGGCAC<br>CGTAAATGTC<br>CGACTATGGG<br>TGAGCAATGG<br>AACCGCACGT<br>GTACGGTTTT<br>TTGTGATATC<br>AGCATTGCTT<br>GCTCTTTATT<br>TGAGCGGGC<br>AATGCTTTTT<br>TTATTCTCAT<br>AACGGAGGT<br>AGACAGGAT<br>GG |
| PDB RNA pool | DNA template was prepared previously[4]. | | |
| *dhfr* | PURExpress Control DHFR Plasmid (New England Biolabs) was used as *in vitro* transcription template. | | |

**Supplementary Table 3** | Reference sequences of RNAs.

| RNA | Sequence |
| --- | --- |
| MS2 | GGGAACGACTCGAGTAGAGTTCCAGGTCGAATCTTCAAACGACGACGATCACGCGTCGCTCCAGTATTCCAGGGTTCACTCCAGGTCGAATCTTCAAAGTGTTGTTTGTCGTTCCTTT |
| MS2 14_15insU | GGGAACGACTCGAGTAGAGTTCCAGGTCGAATCTTCAAACGACGACGATCACGTCGTCGCTCCAGTATTCCAGGGTTCACTCCAGGTCGAATCTTCAAAGTGTTGTTTGTCGTTCCTTT |
| MS2 14_15insC | GGGAACGACTCGAGTAGAGTTCCAGGTCGAATCTTCAAACGACGACGATCACGCCGTCGCTCCAGTATTCCAGGGTTCACTCCAGGTCGAATCTTCAAAGTGTTGTTTGTCGTTCCTTT |
| MS2 17U>C | GGGAACGACTCGAGTAGAGTTCCAGGTCGAATCTTCAAACGACGACGATCACGCGCCGCTCCAGTATTCCAGGGTTCACTCCAGGTCGAATCTTCAAAGTGTTGTTTGTCGTTCCTTT |
| MS2 17delU | GGGAACGACTCGAGTAGAGTTCCAGGTCGAATCTTCAAACGACGACGATCACGCGCGCTCCAGTATTCCAGGGTTCACTCCAGGTCGAATCTTCAAAGTGTTGTTTGTCGTTCCTTT |
| TPP riboswitch | GGCCAAACGACTCGGGGTGCCCTTCTGCGTGAAGGCTGAGAAATACCCGTATCACCTGATCTGGATAATGCCAGCGTAGGGAAGTCACGGACCACCAGGTCATTGCTTCTTCACGTTATGGCAGGAGCAAACTATGCAAGTCGACCTGCTGGGTTCAGCGCAATCTGCGCACGCGTTACAC |
| guanine riboswitch | GGGAATATAATAGGAACACTCATATAATCGCGTGGATATGGCACGCAAGTTTCTACCGGGCACCGTAAATGTCCGACTATGGGTGAGCAATGGAACCGCACGTGTACGGTTTTTTGTGATATCAGCATTGCTTGCTCTTTATTTGAGCGGGCAATGCTTTTTTTATTCTCATAACGGAGGTAGACAGGATGG |
| *dhfr* | GGGTCTAGAAATAATTTTGTTTAACTTTAAGAAGGAGATATACATATGATCAGTCTGATTGCGGCGTTAGCGGTAGATCGCGTTATCGGCATGGAAAACGCCATGCCGTGGAACCTGCCTGCCGATCTCGCCTGGTTTAAACGCAACACCTTAAATAAACCCGTGATTATGGGCCGCCATACCTGGGAATCAATCGGTCGTCCGTTGCCAGGACGCAAAAATATTATCCTCAGCAGTCAACCGGGTACGGACGATCGCGTAACGTGGGTGAAGTCGGTGGATGAAGCCATCGCGGCGTGTGGTGACGTACCAGAAATCATGGTGATTGGCGGCGGTCGCGTTTATGAACAGTTCTTGCCAAAAGCGCAAAAACTGTATCTGACGCATATCGACGCAGAAGTGGAAGGCGACACCCATTTCCCGGATTACGAGCCGGATGACTGGGAATCGGTATTCAGCGAATTCCACGATGCTGATGCGCAGAACTCTCACAGCTATTGCTTTGAGATTCTGGAGCGGCGGTAA |
| *EZH2* mRNA target region | CACTCCTTTCATACGCTTTTCTGTAGGCGATGTTTTAAATATGACTGCTTCCTACATCCTTTTCATGCAACACCCAACACTTATAAGCGGAAGAACACAGAAACAGCTCTAGACAACAAACCTTGTGGACCACAGTGTTACCAGCATTTGGAGGGAGCAAAGGAGTTTGCTGCTGCTCTCACCGCTGAGCGGATaAAGACCCCACCAAAACGTCCAGGAGGCCGCAGAAGAGGACGGCTTCCCAATAACAGTAGCAGGCCCAGCACCCCCACCATTAATGTGCTGGAATCAAAGGATACA |

| | |
| --- | --- |
| MS2 RNA for *in cellulo* editing assay | GATGTAACTGAATGAAATGGTGAAGGACGGGTCCAGTAGGCTGCTT<br>CGGCAGCCTACTTGTTGAGTAGAGTGTGAGCTCCGTAACTAGTTACA<br>TCATCTGAATTCTAGAGGATCCTACGGTACTTATTGCCAAGAAAGCA<br>CGAGCATCAGCCGTGCCTCCAGGTCGAATCTTCAAACGACGACGAT<br>CACGCGTCGCTCCAGTATTCCAGGGTTCATCAGATCCTACGGTACTT<br>ATTGCCAAGAAAGCACGAGCATCAGCCGTGCCTCCAGGTCGAATCT<br>TCAAA |

**Supplementary Table 4** | Primers for reverse transcription and cDNA amplification.

| Sequence | Use |
| --- | --- |
| TGGAGTTCAGACGTGTGCTCTTCCGATCTGGGTTTAAACTCAATGGTGATGG | MS2 editing in cell assay, reverse transcription and cDNA PCR reverse primer |
| ACACTCTTTCCCTACACGACGCTCTTCCGATCTNNNNGCAGCCTACTTGTTGAGTAGAG | MS2 editing in cell assay, cDNA PCR forward primer |
| AAAGGAACGACAAACAACAC | MS2 editing *in vitro* assay, reverse transcription |
| ACACTCTTTCCCTACACGACGCTCTTCCGATCTNNNNNNGGGAACGACTCGRGTRGRGT | MS2 editing *in vitro* assay, cDNA PCR forward |
| TGGAGTTCAGACGTGTGCTCTTCCGATCTAAAGGAACGACAAACAACAC | MS2 editing *in vitro* assay, cDNA PCR reverse |
| ACACTCTTTCCCTACACGACGCTCTTCCGATCTNNNNGGCCRRRCGRCTCGGGGT | TPP PCR forward primer |
| TGGAGTTCAGACGTGTGCTCTTCCGATCTGYGYAACGCGYGCGCAGA | TPP reverse transcription and PCR reverse primer |
| ACACTCTTTCCCTACACGACGCTCTTCCGATCTNNNNGGGRRTRTRRTRGGRRCRCT | guanine PCR forward primer |
| TGGAGTTCAGACGTGTGCTCTTCCGATCTCCAYCCYGYCYACCYCCG | guanine reverse transcription and PCR reverse primer |
| CGAGATCGGCAGGCAGG | *dhfr* reverse transcription |
| GGGTCTAGAAATAATTTTGTTTAAC | *dhfr* cDNA PCR forward |
| GGCAGGTTCCACGGCATG | *dhfr* cDNA PCR reverse |
| TTTTTTTTTTTTTTT | *EZH2* reverse transcription |
| ACACTCTTTCCCTACACGACGCTCTTCCGATCTNNNNCACTCCTTTCATACGCTTTTCTG | *EZH2* cDNA PCR forward |
| TGGAGTTCAGACGTGTGCTCTTCCGATCTTGTATCCTTTGATTCCAGCAC | *EZH2* cDNA PCR reverse |
| CAGACGTGTGCTCTTCCGATCT | PDB RNA reverse transcription and cDNA PCR reverse primer |
| ACACTCTTTCCCTACACGACGCTCTTCCGATCTNNNNNNGGGAACGACTCGRGTRGRGT;<br>ACACTCTTTCCCTACACGACGCTCTTCCGATCTNNNNNGGGAACGACTCGRGTRGRGT;<br>ACACTCTTTCCCTACACGACGCTCTTCCGATCTNNNNGGGAACGACTCGRGTRGRGT;<br>ACACTCTTTCCCTACACGACGCTCTTCCGATCTNNNGGGAACGACTCGRGTRGRGT | PDB RNA cDNA PCR forward primers, mixed equivalently. |
